# Transcranial photoacoustic metasurface

**DOI:** 10.64898/2026.12.14.773834

**Authors:** Shisheng Zhang, Huiling Chen, Yi Huang, Zhen Luo, Hengrong Lan, Fei Gao

## Abstract

Precise control over the spatial distribution of acoustic energy underpins ultrasound imaging, non-invasive neuromodulation and acoustic manipulation. The finite temporal correlation of broadband pulses offers a means of exploiting transient interference to form spatially separated foci, continuous contours and low-response regions. In heterogeneous media, however, path-dependent delays, attenuation and waveform distortion make it difficult for conventional single-frequency phase matching to maintain interference across the spectrum. Here we introduce a photoacoustic metasurface that encodes acoustic fields directly at their source, integrating broadband sound generation, spatial field synthesis and aberration precompensation within the three-dimensional emitting geometry. Using time-domain reciprocity, we incorporate the spatial constraints of the target and the signed propagation waveforms into the design of emitter positions. In three-dimensional full-wave simulations at a centre frequency of 5 MHz and a fractional amplitude bandwidth of 40%, varying only the emitter heights reduced the transcranial focal offset from 2.10 to 0.06 mm and increased the target peak absolute pressure to 6.84 times that of a matched spherical cap. Spectral reconstruction yielded amplitude ratios of 5.24–7.58 at five sampled frequencies spanning 4–6 MHz and a corrected half-amplitude band of 4.12–5.92 MHz. Surfaces designed for different targets and skull models further reconstructed multiple foci, continuous contours and complex patterns containing enclosed gaps. By using the positions of acoustic emission as design variables, this approach offers an optically driven route to broadband structured acoustic fields through heterogeneous media.

## Introduction

From particle manipulation (*1–3*) to targeted neuromodulation (*4–6*), the spatial selectivity of acoustic applications depends largely on the distribution of the acoustic field. Acoustic holography extends conventional single-point focusing to multiple foci and structured fields with prescribed contours (*7–10*), allowing high responses at multiple locations while preserving low-response regions between adjacent targets. As targets extend from isolated foci to continuous contours and multicomponent patterns, field design must establish constructive interference within the target while controlling pressure in its surroundings.

Broadband ultrasound introduces temporal selectivity into this spatial control. For a monochromatic wave, relative delays differing by an integer number of periods give the same phase relation. For a broadband pulse, the periods differ across the spectrum, and phase matching at the centre frequency alone does not guarantee coherent superposition of the full waveforms. For pulses with similar spectral shapes, a larger bandwidth gives a shorter characteristic correlation time, improving the temporal discrimination between contributions intended to arrive together and those with appreciably different delays. The relative timing and superposition of pressure transients can thus be used to control pressure reinforcement in the target and the response outside it. This temporal selectivity provides a physical basis for separating foci, forming continuous contours and preserving low-response regions, although the resulting spatial selectivity also depends on the aperture, emitter arrangement and propagation medium.

Acoustic metasurfaces control the transmission or reflection of an incident field through spatially distributed scattering elements (*11–14*). Conventional phase-based metasurfaces prescribe local phase responses around a selected frequency, whereas broadband achromatic designs also engineer dispersion and group delay to preserve acoustic function across frequencies (*15*). Photoacoustic emission offers a distinct physical route. Absorption of a short optical pulse generates transient thermoelastic pressure and can directly launch broadband sound (*16–18*). Shaped photoacoustic emitters and amplitude holograms have produced focused and structured fields (*19–21*), and miniature optically driven ultrasound sources have enabled spatially targeted neural stimulation (*22–24*). Under synchronous optical excitation, the position of each emitter sets its propagation paths and relative delays to points throughout the field. The emitting geometry can therefore encode broadband transient interference without a separate incident acoustic field or wavefront-modulating structure.

Heterogeneous media complicate this geometric encoding. In the skull, spatial variations in sound speed, density and absorption produce path-dependent delays and frequency-dependent attenuation, distorting the waveforms that reach the target (*25–29*). Broadband aberration-correcting lenses, computed tomography (CT)-based transcranial focusing and acoustic holography have enabled broadband focusing through aberrating layers, transcranial multifocal focusing and multifrequency field control (*30–37*). Time-reversed photoacoustic waveforms can also provide information about propagation in heterogeneous media (*38*). Building on these advances, we address how the propagation response can be encoded directly into a photoacoustic emitting surface: how should the emitter positions be arranged so that broadband pressure transients form the prescribed high-pressure regions after crossing heterogeneous media, while maintaining low responses between targets and within enclosed gaps? This problem requires the geometry to account for transient interference and spatial constraints throughout the field, rather than only the travel times to a single focus.

Here we introduce a photoacoustic metasurface whose three-dimensional emitting geometry encodes both the prescribed field and the propagation response of the medium. A model of signed transient pressure superposition connects emitter positions to the spatial acoustic field. Time-domain reciprocity yields the waveforms associated with candidate emitter positions, and medium-dependent multifrequency or time-domain propagation models, combined with full-wave feedback, determine the emitter heights. In CT-derived skull models, synchronous excitation with fixed lateral coordinates and equivalent-source amplitudes within each design allows transcranial focusing and structured-field reconstruction through axial geometric corrections alone. Spectral and spatial analyses show that the correction enhances transient target pressure while preserving a broadband response. The numerical results, ranging from isolated foci to continuous contours and multicomponent patterns, connect the prescribed field and medium response to the geometry of the photoacoustic emitting surface.

## Results

### Geometric encoding of acoustic emission

Under synchronous optical excitation, the geometry of the emitting surface sets the propagation paths and relative arrival times of the pressure transients. Unlike equal-path single-point focusing, a bifocal field requires pressure reinforcement at both targets and a low response in the intervening region. A bifocal surface comprising 797 emitters produced two distinct high-pressure regions in water. Introducing the skull into the propagation path disrupted the interference, distorting the focal contours and reducing the contrast of the gap (Fig. 1a,b).

**Figure 1.**
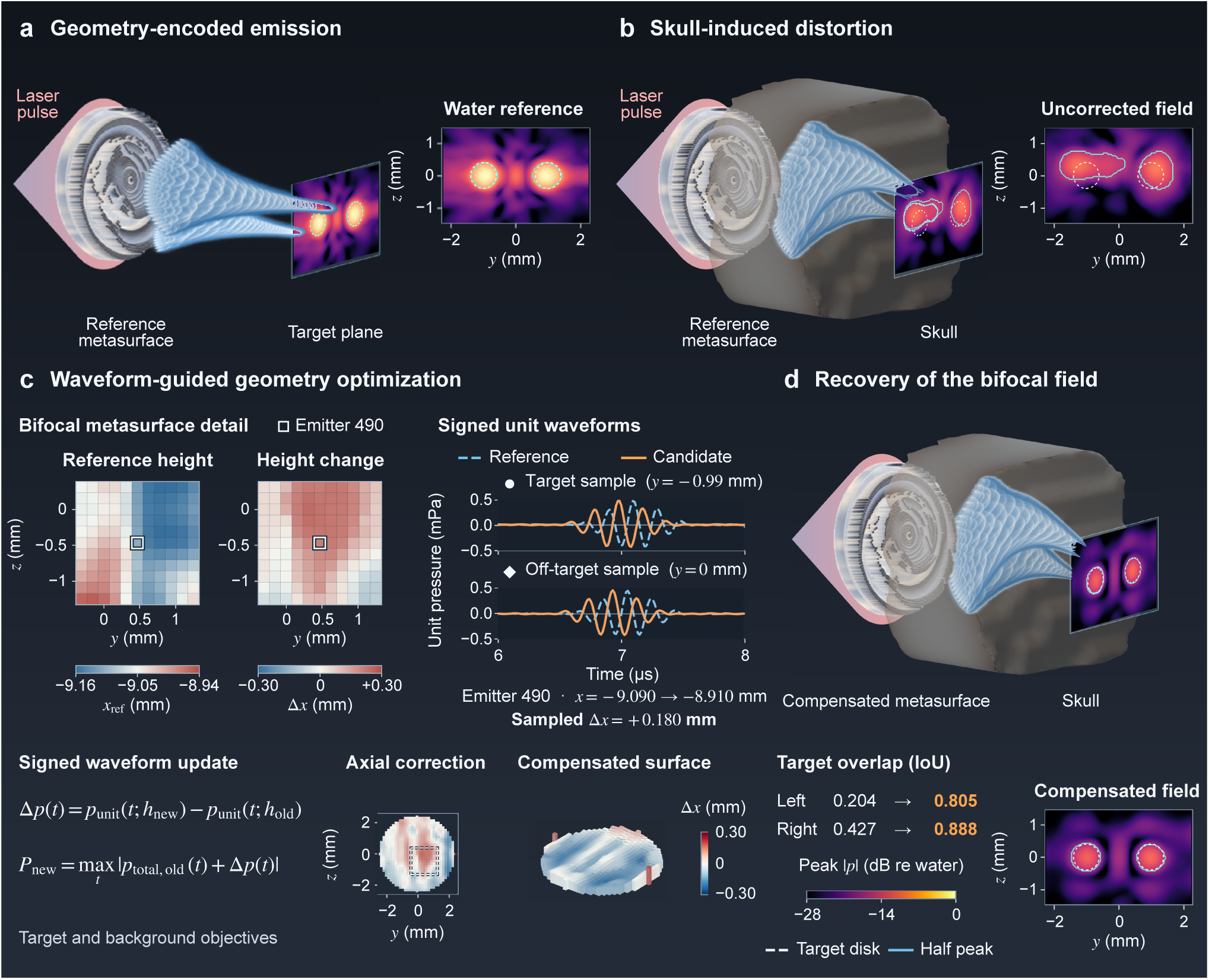
Geometric encoding and recovery of a bifocal field. **a,b** Optical excitation and simulated peak absolute pressure for the same reference surface in water (**a**) and through the skull (**b**). **c** Reference heights *x*_ref_ and axial corrections Δ*x* for the same 11×11 patch of the bifocal metasurface. The dashed box locates the patch and solid squares mark emitter 490. Its actual height change is +0.213 mm. The unit responses correspond to the sampled heights nearest the reference and corrected positions, −9.090 and −8.910 mm, 0.180 mm apart, evaluated inside the left disk and at the midpoint between the disks. **d** Corrected field and IoU for each disk. Pressure maps share a decibel scale referenced to the water field. Dashed circles denote targets and cyan contours the half-maximum regions.

Medium-induced waveform distortion can be precompensated at the source. Moving an emitter axially changes its signed response at positions both inside and outside the target (Fig. 1c). Adding the difference between the responses at the new and old positions to the original waveform predicts the change in transient interference. Correcting the emitter heights across the aperture according to the medium response increased the intersection over union (IoU) of the half-maximum focal regions with their prescribed disks from 0.204 to 0.805 and from 0.427 to 0.888 (Fig. 1d). The emitting geometry thus encodes both the desired contours and compensation for propagation through bone.

### Broadband synthesis of structured acoustic fields

Spatial interference of broadband photoacoustic pulses depends on the temporal overlap of the contributions. In a homogeneous medium, the frequency-domain pressure from a single emitter is proportional to exp(−i2*π f R_i_*/*c_w_*)/*R_i_*, where *R_i_* is the propagation distance and *c_w_* is the sound speed in water. Equal paths align the contributions across the spectrum. Two waves delayed by 0.20 *μ*s remain in phase at 5 MHz but have different phase offsets at 4 and 6 MHz. The finite temporal correlation of the broadband pulse constrains this phase periodicity through its correlation envelope. The positions of the emitters therefore govern the timing and polarity of the interference within and outside the target (Fig. 2a).

**Figure 2.**
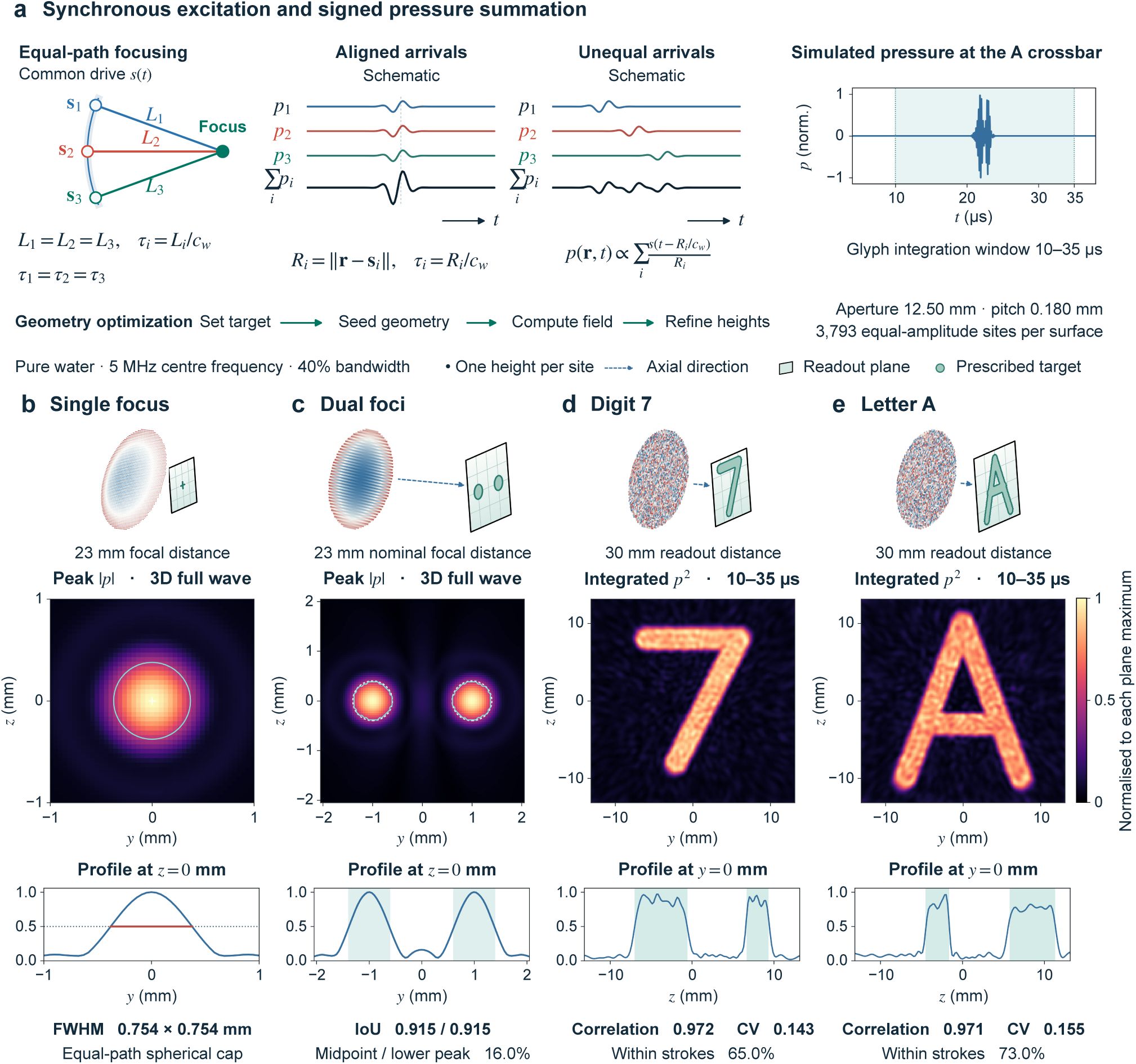
Broadband synthesis of foci and extended patterns in water. **a** Equal-path focusing, signed pulse summation and pressure at the centre of the A crossbar. Shading indicates the integration window. **b,c** Peak absolute pressure from three-dimensional full-wave simulations of one and two foci. Cyan contours delineate the half-maximum regions and dashed white lines indicate target disks. The red segment denotes FWHM. **d,e** Time integrals of squared pressure (10–35 *μ*s) calculated with the retarded Green function. Shading in the profiles indicates target disks or strokes. CV denotes the coefficient of variation within the strokes. Each map and its profile are normalised to the same plane maximum. All designs use 3,793 equal-amplitude sites, a centre frequency of 5 MHz and 40% fractional amplitude bandwidth.

A 3,793-site emitting aperture of nominal diameter 12.50 mm and lateral pitch 0.180 mm supports distinct single- and dual-focus fields through changes in emitter heights alone. A spherical cap of radius 23 mm produced a single focus with a lateral full width at half maximum (FWHM) of 0.754 mm along both axes. Redistributing the heights at the same nominal focal distance produced two foci separated by 2 mm, each with an IoU of 0.915 relative to its target disk. The midpoint peak absolute pressure was only 16.0% of the weaker focal peak (Fig. 2b,c). The analytical and three-dimensional full-wave bifocal maps had a spatial correlation of 0.9993.

Extended patterns require a response along their strokes and low responses beyond their contours and within enclosed gaps. For the digit 7 and letter A in water, the design and evaluation metric was the time integral of squared pressure over 10–35 *μ*s. At a readout distance of 30 mm, the integral distributions computed with the retarded Green function had spatial correlations of 0.972 and 0.971 with the corresponding target masks. The spatial sums within the strokes accounted for 65.0% and 73.0% of the respective evaluation-window totals. The mean integrated response in the enclosed opening of A was only 12.7% of the mean along its strokes (Fig. 2d,e). Geometric encoding at the source thus extends broadband fields beyond isolated foci to continuous strokes and structures with enclosed low-response regions (Supplementary Results S1).

### Path-dependent distortion of broadband waveforms through bone

The effect of the skull on broadband sound depends on the propagation path. For two paths reaching the same intracranial location, pressure transmission decreased with frequency but differed between paths: at 6 MHz, the transmission levels relative to water were −8.72 and −6.17 dB (Fig. 3a). Correcting travel times alone therefore does not capture the broadband response of each path.

**Figure 3.**
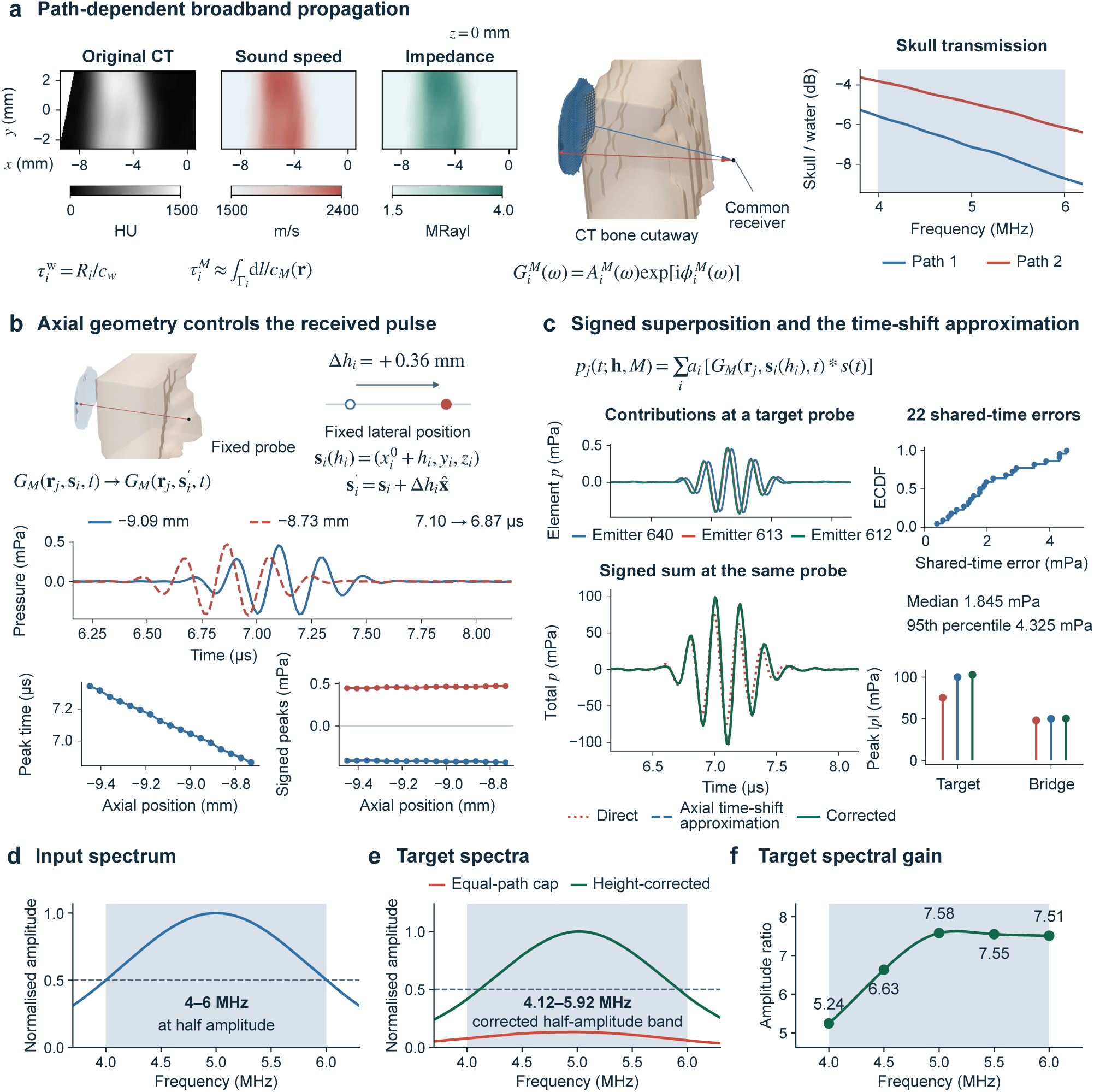
Path-dependent distortion of broadband acoustic waveforms through bone. **a** CT-derived acoustic properties, two propagation paths and pressure transmission spectra relative to water. **b** Signed unit responses at a fixed receiver for different axial emitter positions, with peak arrival times and positive and negative extrema. **c** Individual contributions, total pressure before and after correction, a simplified axial time-shift approximation and peak pressures at the target and between the foci. The empirical cumulative distribution function (ECDF) shows absolute differences at 22 probes, evaluated at the time of the maximum absolute pressure of the reconstructed signed sum. **d** Input amplitude spectrum. **e** Reconstructed target spectra of the matched spherical cap and height-corrected surface under identical equivalent-source amplitudes, both normalised to the maximum of the corrected spectrum. **f** Corrected-to-control spectral amplitude ratio. Markers show the five sampled frequencies. Shading in **d–f** marks the 4–6 MHz input half-amplitude band.

Moving an emitter alters not only the arrival time but also the positive and negative lobes of the received waveform. Advancing an emitter axially by 0.36 mm brought the principal pressure peak forward from 7.10 to 6.87 *μ*s and changed the lobe amplitudes (Fig. 3b). In the bifocal field, retaining position-dependent signed responses captures waveform changes omitted by the axial time-shift approximation (Fig. 3c). The shared-time pressure differences across 22 probes are shown in the figure; their evaluation is described in Methods and Supplementary Results S1.

Geometric precompensation also enhances the broadband spectrum at the target. The spherical-cap control and height-corrected design shared the aperture, excitation and equivalent-source amplitude, with an input half-amplitude band of 4–6 MHz. In the reciprocal-waveform reconstruction, the corrected target spectrum had a half-amplitude band of 4.12–5.92 MHz, retaining 90% of the input width. The spectral amplitudes were 5.24–7.58 times those of the control at the five sampled frequencies, with a maximum gain of 7.62 within the band (Fig. 3d–f). The reconstructed waveform gave a target peak absolute pressure gain of 6.94, within 1.5% of the matched full-wave gain of 6.84. The enhancement thus extended across the input band rather than being confined to its centre frequency.

### Medium-aware geometric inverse design

Connecting the target field to the medium response requires determining how changes in emitter position alter transient pressure throughout the field. For two target disks of diameter 0.80 mm with centres 2 mm apart, the water-designed surface provides the direct-transmission control, whereas the travel-time (TT) surface provides a medium-dependent initial geometry based on relative delays through bone (Fig. 4a). Both reference surfaces use fixed lateral coordinates and equal-amplitude excitation.

**Figure 4.**
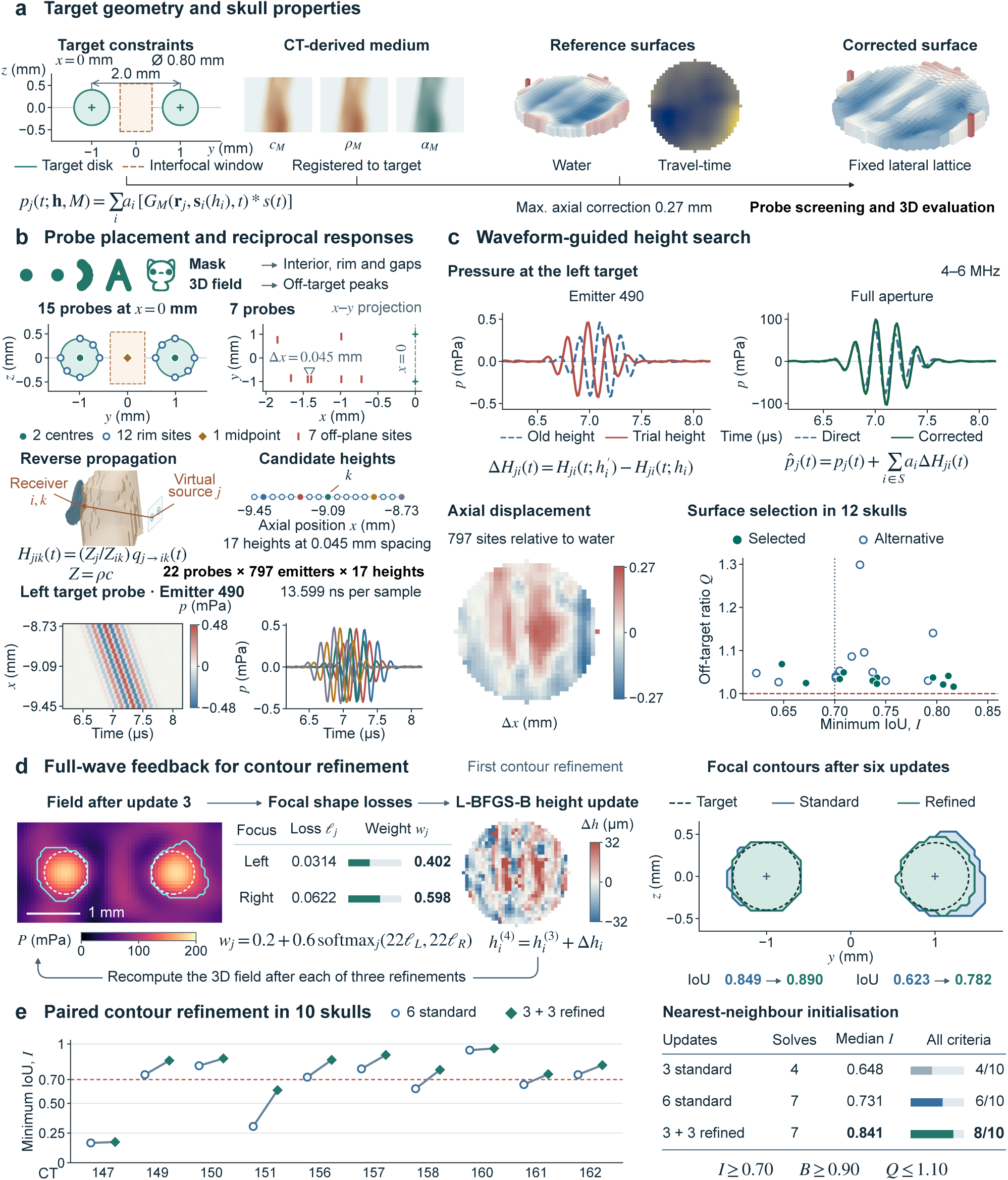
Medium-aware geometric inverse design and contour refinement. **a** Bifocal target, water reference and corrected surface. The travel-time (TT) surface and medium properties are from a separate skull. **b** Target masks and probe positions. Fifteen probes lie in the target plane. Seven are projected onto the *x*–*y* plane. Δ*x* marks the axial separation of two adjacent probes. The map shows impedance-scaled responses at the left target centre for 17 heights of emitter 490. Five traces correspond to the coloured markers. **c** Single-emitter and full-aperture waveforms, axial displacements from the water reference (maximum magnitude, 0.27 mm) and surface selection in 12 skulls. Filled and open symbols denote selected and alternative surfaces. Dashed lines indicate *I* = 0.70 and *Q* = 1. **d** Contour refinement in CT158. Cyan lines mark half-maximum contours after three updates. Dashed circles indicate targets. The larger shape loss on the right gives that focus more weight. Each refinement calibrates a multifrequency model to the current full-wave field, jointly optimises emitter heights and recomputes the field. Displacements at update four and contours after six standard updates (blue) or three standard updates plus three refinements (green). **e** Paired minimum IoUs for the ten skulls used to develop and compare refinement. The dashed line marks 0.70. Both protocols used seven full-wave solves per skull, including the initial field. Joint criteria are *I* ≥ 0.70, focal balance *B* ≥ 0.90 and off-target ratio *Q* ≤ 1.10.

Acoustic reciprocity maps the propagation response at each spatial constraint to the entire candidate emitting aperture in a single propagation. For additive pressure sources, impedance scaling converts the reciprocal waveforms into equivalent forward unit responses. In the bifocal example, 22 reciprocal propagations yielded 298,078 signed waveforms for 17 candidate heights at each of 797 emitters (Fig. 4b). The difference between responses at the old and new heights reconstructs the updated transient pressure (Fig. 4c). Bifocal height optimisation itself uses a multifrequency model (equation (7)), with full-wave fields calibrating subsequent updates. The target and propagation response thereby constrain the geometry beyond travel-time correction at a single point.

For the fixed bifocal target in 12 additional skull models, we quantified contour reconstruction by the smaller disk IoU (*I*) and off-target pressure by the ratio *Q* of the largest peak outside the two target spheres in the three-dimensional evaluation region to the weaker focal peak. The updated surface was selected in 11 of 12 skulls, and ten selected surfaces achieved *I* ≥ 0.70. The three-dimensional off-target peaks remained above the weaker focal peaks, indicating that target-plane contours and volumetric pressure selectivity require distinct constraints (Fig. 4c; Supplementary Results S2).

Full-wave feedback extends the geometric design beyond the initial probes by identifying local off-target pressure maxima within the three-dimensional intracranial evaluation region and including them in the height optimisation. In the ten of the 12 skulls used for evaluation with fixed feedback parameters, adaptive feedback reduced the median *Q* from 1.051 for the initial surfaces to 1.003. Complete paired results, contour changes and grid sensitivity are reported in Supplementary Results S2, Supplementary Figs. S1 and S2, and Supplementary Tables S3 and S5.

Medium-dependent geometric corrections can also inform initial surface designs for other skulls. A reference library was constructed from the selected surfaces of ten of the 12 skulls. For ten additional skulls outside the library, estimated height residuals were added to their individual TT reference surfaces. After the same three updates, residual-based initialisation increased the median *I* from 0.307 to 0.647–0.651, showing that residuals from existing designs provide useful initial conditions for different skull models (Supplementary Results S3, Supplementary Figs. S3 and S4, and Supplementary Table S4).

For targets containing multiple spatial features, their contour errors must be coordinated within a single emitting surface. Assigning a greater weight to the focus with the larger shape deviation increased the left and right focal IoUs in the example in Fig. 4d from 0.849 and 0.623 to 0.890 and 0.782, respectively. With seven full-wave solves per skull under either protocol, contour refinement improved *I* in each of the same ten skulls used for the initialisation comparison and refinement development (Fig. 4e). The improvement in contour fidelity was accompanied by a slight increase in *Q* and a decrease in the target-plane share of squared peak absolute pressures, reflecting a trade-off between contour reconstruction and spatial pressure distribution (Supplementary Results S3).

### Transcranial reconstruction of structured acoustic fields

Geometric encoding extends from isolated foci to targets with different spatial scales and connectivity. The following CT-based three-dimensional compressional-wave simulations evaluate the local peak absolute pressure in the intracranial region. The equivalent-source amplitude was fixed within each geometry comparison (Fig. 5a).

**Figure 5.**
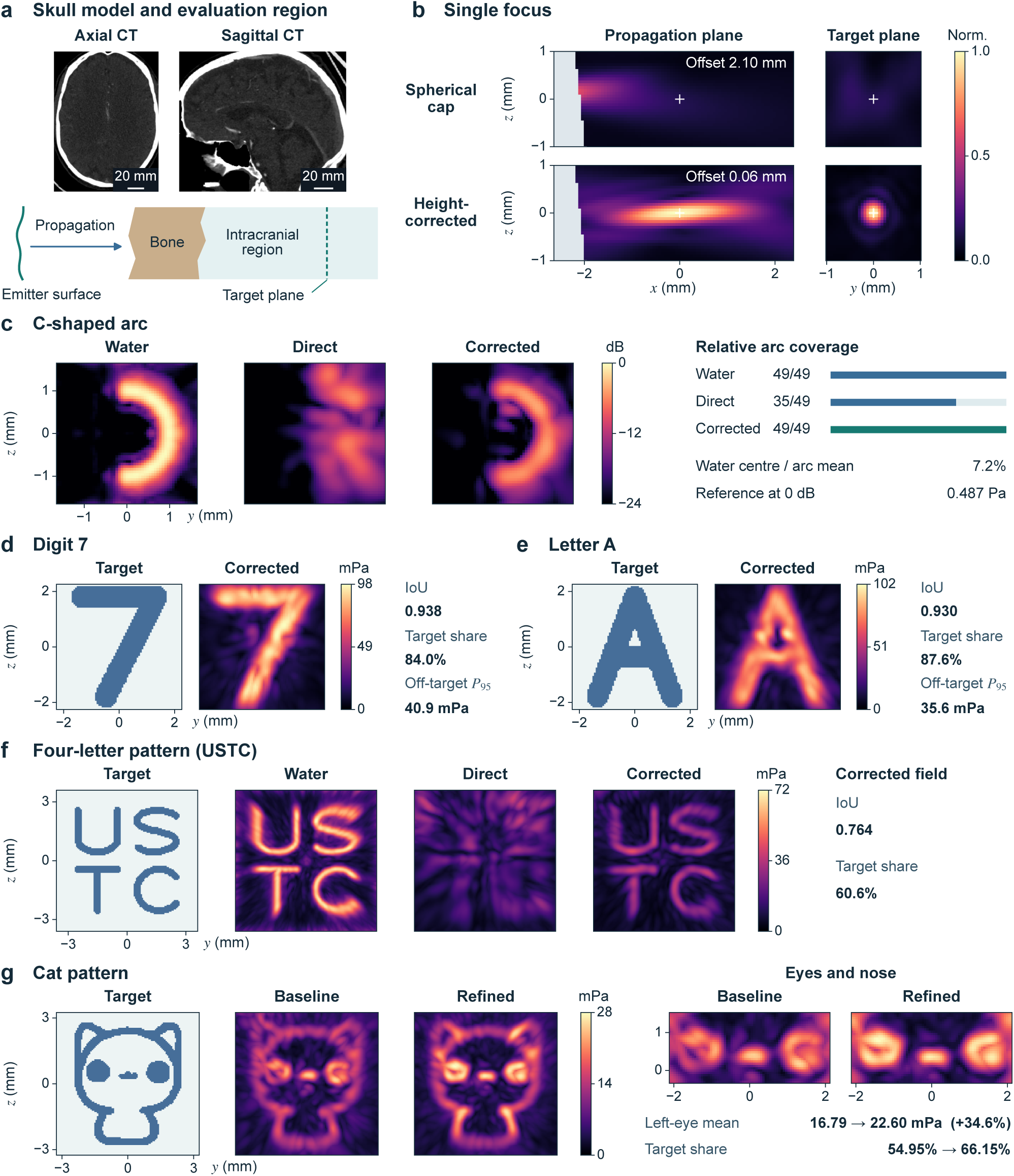
Three-dimensional full-wave simulations of transcranial field reconstruction. **a** Axial and sagittal skull CT sections, emitting surface and intracranial evaluation region. The dashed line denotes the target plane. **b** Spherical cap and height-corrected surface under identical equivalent-source excitation. Crosses indicate the target. Offset is the distance to the strongest intracranial peak. The four sections are referenced to the corrected focal peak. **c** C-shaped arc in water, through the skull without correction and after height correction. Relative coverage counts positions reaching at least 50% of the maximum among the 49 arc samples in each field. **d,e** Target masks and corrected fields for digit 7 and letter A. **f** USTC mask and fields under the three conditions in **c**. **g** Cat mask, baseline and refined fields, with enlarged views of the eyes and nose. The left-eye mean is the mean peak absolute pressure *P* within that feature. In **d–g**, target share is the fraction of the sum of squared local peak pressures *P*^2^ within the target-plane window that lies inside the mask. *P*_95_ is the off-mask 95th percentile of *P*. Pressure maps within each panel share a colour scale.

Single-point focusing illustrates the effect of geometric precompensation on localisation and pressure. In the same skull model, two 9,361-emitter surfaces were compared: a spherical cap centred on the target and a height-corrected surface determined from the broadband propagation response. Geometric correction reduced the distance between the strongest intracranial peak and the target from 2.10 to 0.06 mm (one simulation grid interval), while the target peak absolute pressure reached 6.84 times that of the spherical cap. The corrected focus had lateral FWHMs of 0.41 and 0.43 mm and an axial FWHM of 2.61 mm (Fig. 5b; Supplementary Results S4).

Continuous contours require high-pressure regions to extend along a prescribed path. Direct transmission through the skull interrupted the C-shaped arc: the number of samples reaching half the maximum among the arc samples in each field fell from 49/49 in water to 35/49. Medium-dependent geometric correction restored all 49 positions to above or at the corresponding threshold (Fig. 5c). This relative coverage metric describes spatial continuity along the arc.

For targets with turning strokes or enclosed gaps, the geometric design constrains the strokes and the pressure near their boundaries. The corrected transcranial fields for the digit 7 and letter A achieved mask IoUs of 0.938 and 0.930, respectively, and the sums of squared local peak absolute pressures within the masks accounted for 84.0% and 87.6% of the corresponding target-plane evaluation-window totals (Fig. 5d,e). The design for A also constrained the triangular opening. This squared-peak share is distinct from the time-integrated squared pressure metric used for the water glyphs (Methods).

Multicomponent targets additionally require the spatial gaps between features to be encoded. Direct transmission of the USTC pattern through the skull blurred the letter boundaries and gaps. The medium-corrected field restored the spatial structure of the two rows of letters, with a mask IoU of 0.764 and a target share of 60.6% (Fig. 5f).

Multiscale patterns also require pressure to be distributed among local features. The eyes, nose and outline of the cat pattern were subject to distinct spatial constraints. Local refinement increased the mean peak absolute pressure in the initially weaker left-eye region from 16.79 to 22.60 mPa (34.6%) and the target share from 54.95% to 66.15% (Fig. 5g). Complete regional metrics are provided in Supplementary Results S4 and Supplementary Table S12. These results show how constraints at different spatial scales can be translated into emitter heights while the source amplitudes remain fixed within each design.

### Geometric architectures of photoacoustic metasurfaces

Distinct spatial acoustic functions can be mapped to different three-dimensional geometries within a common emitting aperture. For the same skull model, all six surfaces used a nominal aperture of 12.50 mm, a lateral pitch of 0.180 mm and 3,793 emitters with equal amplitudes within each design (Fig. 6). The target field and medium response determine the axial coordinates while the lateral layout remains fixed.

**Figure 6.**
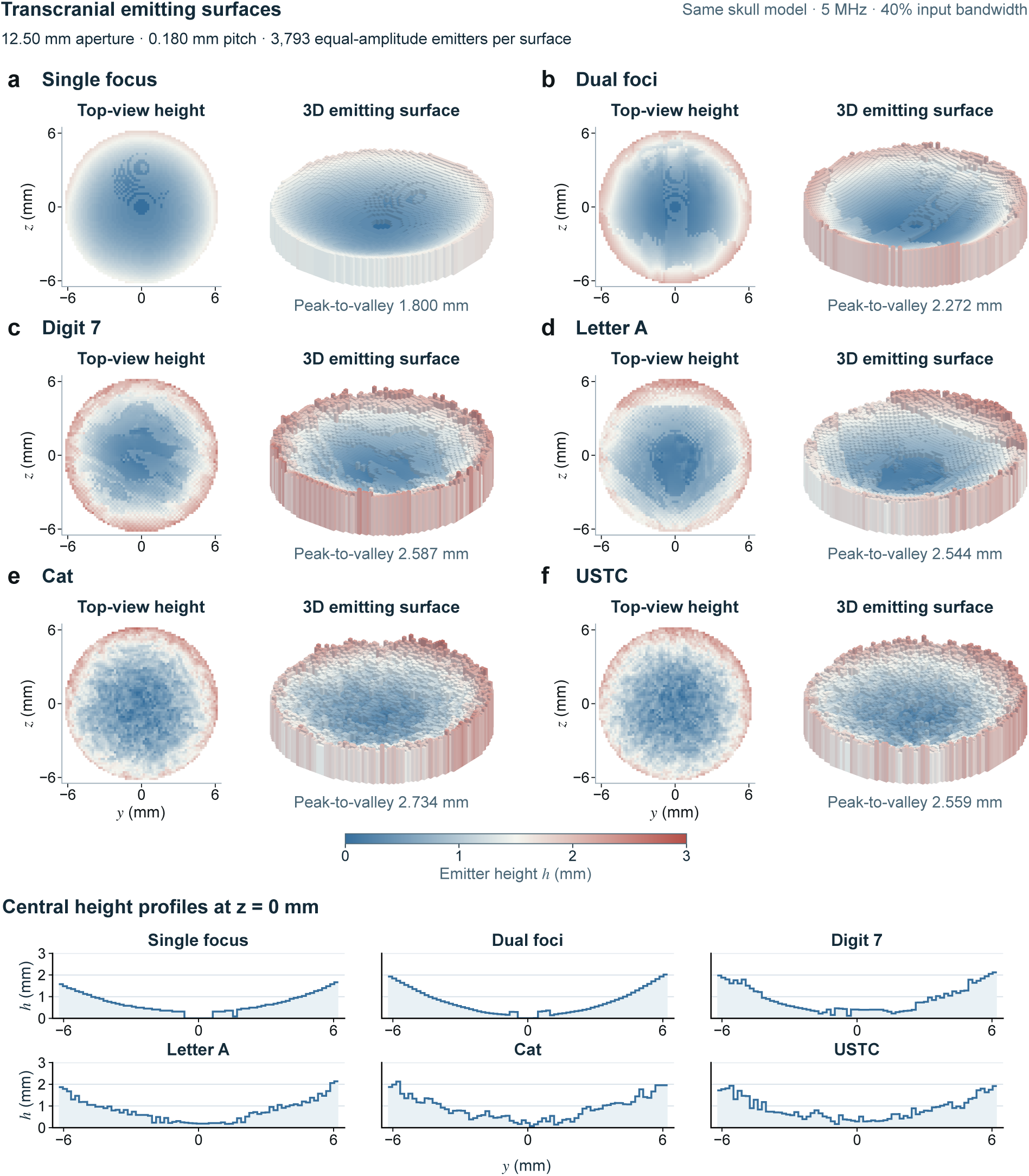
Geometric architectures of photoacoustic metasurfaces. **a–f** Height maps and three-dimensional renderings of numerical emitter coordinates for a single focus, two foci, digit 7, letter A, a cat and USTC. All six designs use the same skull model, nominal 12.50 mm aperture and 0.180 mm pitch. Each of the 3,793 sites has the same equivalent amplitude within a given design. Amplitudes may differ between designs. The simulated pulse has a centre frequency of 5 MHz and 40% fractional amplitude bandwidth. Heights are measured from the most upstream site on each surface and plotted on a common colour scale. The central profiles follow *z* = 0 mm.

The single-focus surface retains a bowl-like profile, whereas the bifocal surface has additional height variations on either side of its centre. The digit 7, letter A, cat and USTC surfaces each have distinct height distributions (Fig. 6a–f). Across the six structures, peak-to-valley heights range from 1.800 to 2.734 mm. Full-wave results for the common-aperture single- and dual-focus designs are given in Supplementary Results S5; the other four geometries correspond to the transcranial fields in Fig. 5d,e,g,f. The emitter coordinates obtained from the field constraints provide geometric specifications for physical photoacoustic emitting structures. Patterned illumination (*39*, *40*) and deformable substrates (*41*) offer potential routes to controlling source strength and emitter position, respectively.

## Conclusion

The finite temporal correlation of broadband pulses makes emitter position a degree of freedom for controlling transient interference. Photoacoustic metasurfaces encode the target field and medium response into the emitting geometry, integrating sound generation with aberration precompensation. Numerical results show that varying emitter heights alone corrects transcranial focal displacement, enhances the pressure spectrum within the input band and reconstructs multiple foci and extended spatial patterns. The trade-off between contour fidelity and three-dimensional off-target pressure further reveals the role of spatial constraints in structured-field design. This approach offers an optically driven route to broadband acoustic field synthesis through heterogeneous media, specified directly by the emitter coordinates.

## Methods

### Emitting sites and acoustic field calculation

The *x* axis is the nominal propagation axis and *y*, *z* are the lateral coordinates. In an emitting surface of *N* sites, emitter *i* is located at 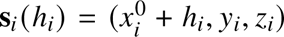, where ℎ*_i_* is the axial correction relative to the reference position 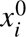. Synchronous excitation by a single laser pulse is represented by a common equivalent pressure waveform *s*(*t*). For linear propagation response *G_M_* in medium *M* and source amplitude *a_i_*, the predicted pressure is

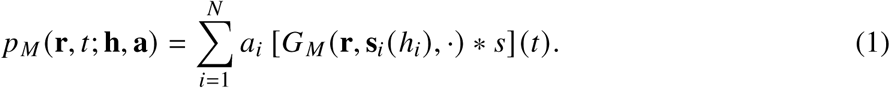

In equation (1), convolution gives the transient response of each emitter; the signed responses are summed on a common time axis. Geometry comparisons vary only axial height, holding lateral coordinates and equivalent pressure amplitudes fixed. The coefficients *a_i_* are equivalent pressure-source amplitudes, distinct from absorbed optical energy or radiated acoustic energy. Water focal fields and all transcranial fields are evaluated by peak absolute pressure *P*(**r**) = max*_t_* | *p_M_* (**r**, *t*) | within the specified recording window. The water digit 7 and letter A are designed and evaluated using the time integral of squared pressure

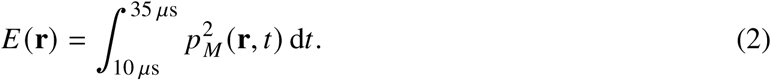

Here *E* (**r**) has units of pressure squared multiplied by time.

### Excitation bandwidth and spectral analysis

Fractional amplitude bandwidth is defined as ( *f_H_* − *f_L_*)/ *f_c_*, where *f_c_* is the centre frequency and *f_L_* and *f_H_* are the lower and upper half-amplitude frequencies (4 and 6 MHz for 40% bandwidth). Fourier transformation of equation (1) gives *P_M_* (**r**, *f*) = *S*( *f*) ∑*_i_ a_i_G_M_* (**r**, **s***_i_*, *f*), where *S*( *f*) is the source spectrum and *G_M_* is the frequency-domain propagation response. Figure 3f shows the corrected-to-control spectral amplitude ratio at identical source amplitudes.

Three-dimensional k-Wave reciprocal simulations in water and through the skull used a 0.045 mm grid, identical source and receiver nodes, excitation and pressure mapping. After applying a 0.29 *μ*s taper at each end of the time window, pressure transmission was calculated as 20 log_10_(|*P*_skull_( *f*) |/|*P*_water_( *f*) |). For the single focus, signed reciprocal responses on the 0.045 mm grid were linearly transformed to the 40% bandwidth excitation before waveform summation and spectral calculation. The resulting time-domain gain was compared with matched full-wave simulations on a 0.060 mm grid. The calibrated transfer responses were applied to the 40% bandwidth pulse to obtain the waveforms in Fig. 3b,c. The errors in reconstructed bifocal waveform peaks relative to forward simulations were 2.15% and 3.12% for direct transmission and correction, respectively.

### Emitting surface design and field calculation in water

Water sound speed and density were 1,500 m/s and 1, 000 kg m^−3^. The nominal aperture was 12.50 mm, with 3,793 equal-amplitude emitters at 0.180 mm pitch. The spherical cap had a radius of 23 mm and equal paths to the focus. The bifocal design had a nominal source-to-target distance of 23 mm and target disks of radius 0.40 mm centred at (0, ±1, 0) mm. Signed delayed pulses were used to optimise the bifocal surface. Both designs were evaluated by three-dimensional k-Wave simulations on a 0.045 mm grid. For the single focus, linear interpolation along each lateral axis located the two half-maximum crossings. Water comparisons held the sum of source amplitudes fixed, and each focal-plane map was normalised to its own maximum.

For the water digit 7 and letter A, candidate heights ranged from −1.35 to +1.35 mm at 0.045 mm intervals. Equation (2) was evaluated with the retarded Green function in a plane 30 mm from the nominal emitting surface. For pixel *j* in the evaluation region Ω, let *E _j_* denote the integrated response, *E̅*_stroke_ the mean within the strokes, *T_j_* the target value and *w _j_* the pixel weight. The design minimises

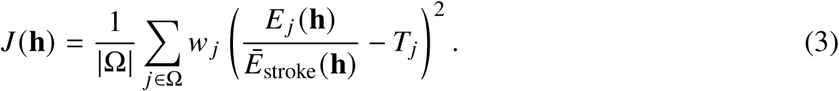

Weights in equation (3) have a mean of one over the evaluation window. Before normalisation, the base weight was 1, with increments of 1.05 inside the strokes, 2.0 inside enclosed gaps and 0.55 within 0.40 mm of the contour, added where regions overlap. Optimisation used a weighted sum of squared spectral amplitudes at 13 frequencies over 3.2–6.8 MHz; after height quantisation, evaluation used 51 frequencies over 2.5–7.5 MHz. For Fig. 2d,e, each delayed impulse was distributed linearly between adjacent samples separated by 0.002 *μ*s, and the summed impulse response was convolved with the excitation. Squared pressure was integrated according to equation (2). Spatial correlation with the mask was calculated on a 0.180 mm grid within |*y*|, |*z*| ≤ 13.25 mm. Stroke share is the sum of integrated responses within the strokes divided by the sum over the window. CV is the within-stroke standard deviation divided by the mean.

### Skull models and travel-time reference surfaces

CT angiograms were obtained from TopCoW (*42*). The matched single-focus comparison, 797-emitter bifocal example and common-aperture designs used the skull model derived from CT082. The local propagation axis was registered to the skull interface, and CT values were mapped to sound speed, density and absorption. Previous studies established relationships between bone sound speed and CT values (*43*), and investigated the effects of bone microstructure and interfacial impedance on transmission (*44*, *45*). Skull aberration also affects transcranial full-wave imaging (*46*).

For bifocal comparisons across skulls, a threshold of 300 Hounsfield units (HU) segmented the local bone layer, and a threshold of 700 HU located its interfaces along the central ray. The target plane lay approximately 3 mm intracranial to the inner bone surface along that ray. For a bone voxel of CT value *H* in HU, let *u* = clip[(*H* − 300)/1700, 0, 1]. Sound speed, density and absorption were set to 1550 + 1250*u* m/s, 1100 + 800*u* kg m^−3^ and 0.20 + 1.30*u* dB/(MHz^1.5^ cm), respectively. Outside bone, the medium was a water-equivalent fluid; the power-law absorption exponent was 1.5. The parameters were interpolated onto the three-dimensional grid, and reference and corrected designs for a given skull shared the same heterogeneous compressional-wave model.

For each skull, slowness (the reciprocal of sound speed) was integrated along each emitter-to-assigned-target-centre path. Subtracting the aperture-mean travel time, converting the relative delays to axial displacements and fitting a smooth displacement surface across the lateral coordinates yielded the TT reference surface.

### Probe placement and reciprocal waveforms

The signed reciprocal-response library for the bifocal example used the spatial sampling shown in Fig. 4b,c. The grid nodes nearest the two target centres were at (0, ±0.990, 0) mm. Four sampling points were offset by 0.405 mm in the positive and negative directions along the lateral axes, and two diagonal samples were offset by 0.270 mm along both axes. The midpoint was at the origin. Seven further probes sampled high-pressure regions at *x* < 0 identified by an earlier three-dimensional simulation. Figure 3c uses the same 22 probes.

A single reciprocal propagation from probe *j* recorded the pressure *q _j_*_→_*_i_*_,*k*_ (*t*) at all 17 candidate heights *k* of each of the 797 emitters *i*. The axial spacing was 0.045 mm and the time sampling interval was 13.599 ns. For additive pressure sources the equivalent forward unit response is *H_jik_* (*t*) = (*Z_j_* /*Z_i_*_,*k*_)*q _j_*_→_*_i_*_,*k*_ (*t*), where *Z* = *ρc* is acoustic impedance. For the set *S* of displaced emitters, the updated pressure and its peak absolute value are

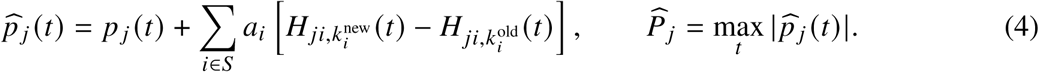

Equation (4) first sums signed responses on a common time axis and then extracts peak absolute pressure. For heights between sampled nodes, four neighbouring waveforms were combined using the cubic Lagrange weights of the forward source. For the bifocal waveforms in Fig. 3c and Fig. 4b,c, archived responses were converted to 40% bandwidth using 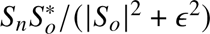, with old and new excitation spectra *S_o_* and *S_n_* and *ε* = 2.2 × 10^−4^ max |*S_o_* |. A cosine taper fell from 1 to 0 as | *f* − 5| increased from 1.65 to 2.10 MHz. The two surfaces required 51 interpolation nodes beyond the recorded range. For these nodes, the nearest recorded waveform at the same lateral position was shifted using axial separation, direction cosine and water sound speed, with first-order spreading correction. The axial time-shift control shifted the original waveform only, by axial displacement divided by water sound speed. At each probe, the absolute difference between the reconstructed and shifted pressures was evaluated at the time when the reconstructed signed sum reached its maximum absolute value.

### Transcranial surface optimisation for different spatial targets

For the targets in Figs. 4 and 5, inverse design follows the signed superposition model of equation (1), determining axial emitter heights for the prescribed target and medium. Lateral coordinates and equivalent-source amplitudes remain fixed during each height search. Different spatial constraints use different numerical solvers: single-point focusing selects discrete heights from reciprocal waveforms; bifocal and extended patterns optimise continuous heights with multifrequency or time-domain propagation models, calibrating pressure changes with full-wave feedback. The time-integrated squared pressure objective of equation (3) applies only to the water glyphs. Initial geometries, sampling, weights and stopping conditions are specified in Supplementary Tables S6–S11.

#### Single focus

A reciprocal source at the origin provided signed responses at 13 heights spaced by 0.045 mm for each of the 9,361 spherical-cap emitters. The initial pulse had a 4.5–5.5 MHz half-amplitude band. A height was selected at each emitter to align lobes of the same polarity at a common time. Complex spectra over 3.75–6.25 MHz were then multiplied by the ratio of new to old excitation spectra, and neighbouring heights were searched. Let *B _f_* and *A _f_* denote the summed spectra after the first selection and a candidate update, respectively, *c_i_* the weighted spectral norm at the initially selected height, and *k_i_* the integer displacement steps from that height. An update was accepted if it increased

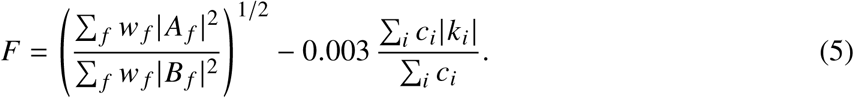

#### Full-wave feedback

For height updates calibrated to a three-dimensional field, let 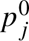 denote the normalised peak absolute pressure at sampled point *j* in the field and *A_j_* (**u**) the model amplitude for axial displacements **u**. Predicted pressure changes are calibrated over the set *D* of target samples as

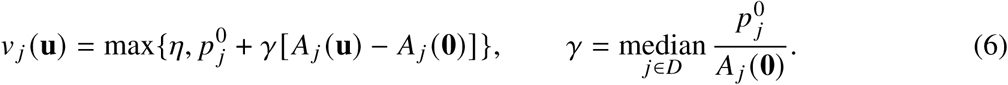

The objective fits *v _j_* to the prescribed distribution, with penalties for exceeding pressure limits and mean-squared displacement regularisation. All heights are optimised jointly using the bound-constrained quasi-Newton method L-BFGS-B. Full-wave feedback updates sample positions, reference pressures or predicted increments; forward validation at fixed geometry is counted separately.

### Dual foci

Let *r _ji_* be the initial path length, *τ_ji_* the transcranial delay, *g_ji_* the relative gain and *b_i_* the reduction in travel time per unit axial displacement. The complex contributions are summed at each frequency before calculating the weighted amplitude

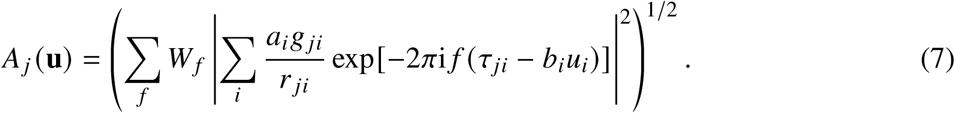

For the single update in Supplementary Fig. S1, we normalised by the higher of the two target-centre pressures and selected the step using predicted contour overlap and loss. For the 12 skulls in Fig. 4c, the geometry was first adapted using each archived field, and the initial 40% bandwidth simulation located the two peaks. Normalisation used the weaker peak, with pressure losses penalised separately at the two locations. Selection between initial and updated surfaces used *I* and *Q* from the two full-wave simulations.

#### Arc and patterns

For the semicircular arc and final whole-pattern searches, water path lengths were recalculated at candidate heights, with skull-dependent delays, gains and calibrated delay slopes. With *s_d_* the normalised time derivative of the drive, *r _ji_* (**u**) the updated distance, *d _ji_* the excess delay and *l _ji_* its local slope, the time-domain model gives

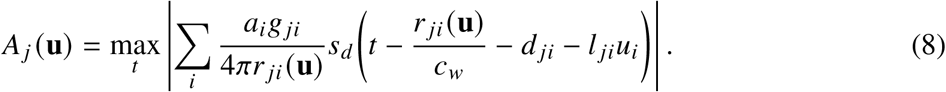

For the arc, normalisation used the mean amplitude in the core of the band. For 7, A, USTC and the cat, predicted pressure changes were calibrated using equation (6), mask boundaries were sampled more densely, and strong off-target peaks in the volume were included. The opening in A and individual cat features received additional weights.

#### Local refinement

Starting from the second whole-pattern update for the cat, we weighted signed waveforms by feature and background region, retaining pressure polarity near each peak. The time-reversed weights were convolved with the drive for reciprocal propagation. Height derivatives of interpolated responses gave local pressure sensitivities. Minimum-norm displacements satisfying feature and background constraints were calculated, then full-wave pressure changes of candidate surfaces were used in a linear programme to combine displacements and compute the resulting three-dimensional field. Subsequent rounds sampled the entire target plane and refreshed volumetric off-target peaks. All 3,793 heights were varied at fixed lateral coordinates and source amplitude (Supplementary Table S12).

### Three-dimensional full-wave feedback and surface selection

Full-wave feedback extends the spatial constraints and calibrates predicted pressure changes. For the representative bifocal case, the starting field was recomputed with a 4–6 MHz pulse, followed by three successive height updates at the same bandwidth. A separate comparison started from the single-update surface in Supplementary Fig. S1. For the 12 additional skulls, feedback parameters were set using two skulls and evaluated on the remaining ten with the procedure fixed. Each case started from its own initial surface. Target-plane samples were supplemented at each round by local maxima and neighbouring voxels in the three-dimensional off-target region. The current full-wave field calibrated a multifrequency model predicting pressure changes for joint height updates. The loss assigned greater weights to strong off-target peaks and penalised reductions in the weaker focal peak, imbalance and deviations of the half-maximum contours from the disks. The three-dimensional field was recomputed after each update (Supplementary Figs. S1 and S2).

Retention *R* is the weaker focal peak *P*_w_ divided by its starting value. The main comparison required *R* ≥ 90%, with 85% and 95% limits also tested. Neither IoU could decrease by more than 0.03 relative to the initial value. Focal balance had to reach at least the smaller of its initial value and 0.95, and the maximum off-target peak could not exceed its initial value. After three rounds, the initial surface and eligible updated surfaces were ranked by full-wave *Q*, retaining the earlier surface in a tie. A fixed-sampling control shared the first update with adaptive sampling; in the next two rounds pressures and weights were refreshed at the original off-target positions. Single-update controls used target-plane samples alone, equal off-target weights, peak-pressure weights or three times the peak-weighted penalty.

### Paired comparison of initial surfaces across skulls

The reference library comprised the selected surfaces marked by filled circles in Fig. 4c for the ten lowest scan numbers among the 12 skulls. Ten other skulls had no role in constructing the library or selecting parameters for the initialisation comparison. At corresponding lateral sites, the height residual for reference skull *j* was 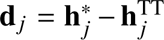. For each test skull, the TT surface alone or the TT surface with a nearest-neighbour, mean or Gaussian-kernel-regression residual was used. All four groups shared feasibility checks, bifocal target, 5 mm aperture, 797 equal-amplitude emitters, excitation spectrum, update algorithm and stopping conditions (Supplementary Fig. S3).

The full field was computed for each initial geometry and after each of three updates, with the third update defining the final design. Joint criteria *I* ≥ 0.70, balance ≥ 0.90 and *Q* ≤ 1.10 were specified in advance for computational-cost comparison; relaxed criteria were *I* ≥ 0.50, balance ≥ 0.80 and *Q* ≤ 1.30. For each set, the first round satisfying all criteria, the number of forward solves and cumulative time were recorded. Cases not satisfying the criteria within four solves were reported separately.

#### Refinement of both focal contours

Contour refinement was developed and compared on the same ten skulls as the initialisation comparison (Fig. 4d,e). Both protocols started with nearest-neighbour initialisation and three standard updates, followed by either three further standard updates or three contour-specific refinements. The L-BFGS-B iteration limits for the final three rounds were 36 and 48 per round, respectively. Each protocol recomputed the full-wave field after each update, corresponding to seven forward solves per skull including the initial field. Final fields were evaluated against the same joint criteria for overlap, balance and off-target pressure.

Each refinement calibrated multifrequency pressure increments to the current full-wave field and located off-target peaks. The smooth maximum within each disk (coefficient 45) was offset to match its full-wave peak at zero displacement. The loss ℓ*_j_* combines squared radial error, eight times the squared half-maximum threshold violation and a penalty for central pressure below 97% of the estimated peak. The combined shape loss and gradient weights were

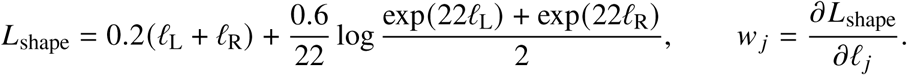

The loss also penalised focal imbalance, peak shortfalls, high off-target pressure and displacement. Displacements were limited to ±0.032 mm per update and ±0.35 mm from the water reference. IoU was measured on the full-wave fields.

### Full-wave simulations and spatial metrics

We used the three-dimensional k-Wave solver (*47–49*). The CT082 bifocal simulation used a 375×180× 180 grid with 0.045 mm spacing. The matched single-focus comparison and common-aperture designs used 0.060 mm spacing, and the 12 additional skulls used 0.0625 mm. With *x* as the propagation axis, we computed peak absolute pressure *P*(**r**) = max*_t_* | *p_M_* (**r**, *t*) |. The target plane is the *y*–*z* plane at *x* = 0. Figure 5 uses a Gaussian-windowed sinusoid with envelope standard deviation 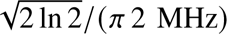. Source peak absolute pressure was normalised to 1 Pa before applying the coefficients in Supplementary Table S6. We used nearest lateral nodes and four cubic axial weights summing to one. For the single focus, the 12 additional skulls and common-aperture designs, interpolation nodes in bone were replaced by the nearest fluid node. The time step did not exceed 0.25Δ*x*/*c*_max_, and the internal perfectly matched layer was max(10, ⌈0.625 mm/Δ*x*⌉) grid points thick.

The intracranial three-dimensional evaluation region was the six-connected component containing the origin among voxels with absorption coefficient below 10^−7^. The axial recording range for the bifocal field was −5.985 ≤ *x* ≤ 3.960 mm in CT082 and −5 ≤ *x* ≤ 4 mm in paired skull comparisons; both used lateral bounds |*y*|, |*z*| ≤ 2.25 mm. The single-focus and common-aperture pattern fields used axial bounds [−6, 4] mm and lateral half-widths of 2.25 and 3.60 mm, respectively.

The maxima of *P* within the two target disks are *P*_−_ and *P*_+_. Each half-maximum threshold defines the eight-connected region containing that peak in the entire target plane. IoU is the intersection area of this region and its target disk divided by their union area. The smaller IoU is *I*, and focal balance is *B* = min(*P*_−_, *P*_+_)/max(*P*_−_, *P*_+_). The maximum *P* outside the two target spheres of radius 0.40 mm within the intracranial evaluation volume is *P*_out_, with *Q* = *P*_out_/min(*P*_−_, *P*_+_). The sum Σ*P*^2^ within the two disks is divided by the corresponding target-plane total, and the sum within the two spheres is divided by the corresponding intracranial evaluation-volume total. Each voxel contributes its own peak, regardless of the time at which it occurs.

For each C-shaped field, *P* was interpolated at 49 equally spaced arc positions. Coverage used half the maximum among these 49 values in the given field. For each pattern in Fig. 5d–g, the IoU threshold was half the 91st percentile of *P* within the target mask in the transcranial field before the first common-aperture pattern update, held fixed within that pattern comparison. The intracranial evaluation windows were |*y*|, |*z*| ≤ 2.4 mm for 7 and A and |*y*|, |*z*| ≤ 3.6 mm for USTC and the cat. For target mask *T* in window Ω, target share is 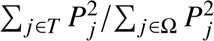. This metric describes spatial concentration of squared local peak absolute pressures, whose peaks need not coincide in time, and is distinct from the time-integrated squared pressure share. The off-mask 95th percentile was calculated over Ω \ *T*. For the cat, *P* was averaged separately within the registered masks of the left eye, right eye, nose and outline. Simulated pressures in Pa were multiplied by 10^3^ to give mPa. Pressure scales linearly with equivalent-source amplitude.

### Matched single-focus control and common-aperture designs

Before discretisation, the spherical cap was centred on the target. Lateral coordinates, excitation, uniform source amplitude and medium were identical in the two single-focus simulations. On the 0.060 mm grid, focal offset was the distance from the target to the intracranial node of maximum *P*; FWHMs were obtained by interpolating half-maximum crossings along the axes. The volumetric IoU of the connected half-maximum region with a fitted equal-volume ellipsoid was also computed. Gain is the ratio of corrected to control *P* at the target. Using 26-neighbour connectivity, we added Δ*x*^2^**I**/12 to the covariance matrix of voxel centres. Its eigenvectors and the square roots of its eigenvalues specified the principal axes and relative semiaxis lengths. The semiaxes were scaled to match the connected volume, and overlap was evaluated on the original grid.

All six surfaces had a nominal aperture of 12.50 mm with 3,793 emitters at 0.180 mm pitch, one height per lateral position. Amplitudes were uniform within each design but could differ between designs. Height maps, centre profiles and three-dimensional renderings in Fig. 6 use the simulated emitter coordinates, with heights referenced to the most upstream site of each surface. Peak-to-valley height is the difference between maximum and minimum heights. Full-wave calculations used these same coordinates and the equivalent-source amplitude for each design. The numerical coordinates specify the geometry; material response, optical excitation, fabrication tolerances and acoustic coupling remain to be characterised in physical devices.

### Computational time and memory

The three-dimensional k-Wave solver (kspaceFirstOrder-CUDA v1.3) ran on a workstation with an NVIDIA GeForce RTX 4090 GPU and AMD Ryzen 9 9950X CPU. The 22 reciprocal propagations in Fig. 4b took 1,257.7 s; reading waveforms, impedance scaling and reconstructing 40% bandwidth responses took a further 14.7 s. The k-Wave logs reported peak host and GPU memory of 1,611 and 3,257 MB. The 24 forward solves for the initial and single-update surfaces in 12 skulls had a median duration of 33.0 s per solve, ranging from 25.6 to 114.9 s. Forward-solve times exclude response-library construction, geometry search and height updates. Detailed times are given in Supplementary Tables S1–S5 and S7.

Total forward-solve times sum the individual k-Wave execution times (Supplementary Table S1). Feedback counts in Supplementary Table S1a refer to skull-specific updates within each comparison. Supplementary Table S7 distinguishes the initial adaptation to 40% bandwidth. Supplementary Table S2 lists paired runs for each skull, additional design-stage simulations and separate script timings for the water patterns in Fig. 2d,e. Supplementary Tables S3–S5 report the multiround feedback, initialisation and grid comparisons separately.

## Data availability

The skull CT scans are available from the public TopCoW CT angiography dataset (*42*). The project data archive contains emitter coordinates, source weights, pressure-field sections, full-wave solver configurations, execution logs and repeat-simulation records for the cases reported here.

## Code availability

Full-wave simulations used k-Wave (*47*, *48*). The project code archive contains scripts for constructing emitting surfaces, summing reciprocal waveforms, searching candidate designs, calculating field metrics and generating figures.

## Notes

### Competing Interest Statement

The authors have declared no competing interest.

