## Supplementary Information for "Transcranial photoacoustic metasurface"


#### Supplementary Results

**Supplementary Results S1. Water fields and transcranial waveforms** In Fig. 2d,e, the within-stroke coefficients of variation for integrated squared pressure were 0.143 and 0.155 for 7 and A, respectively. In Fig. 3a, pressure transmission levels relative to water at 4, 5 and 6 MHz were −5.59, −7.14, −8.72 dB and −3.83, −4.92, −6.17 dB for the two paths, respectively. Across the 22 probes in Fig. 3c, the median and 95th percentile of absolute differences between the axial time-shift approximation and signed reconstruction at the time of the reconstructed absolute peak were 1.845 and 4.325 mPa. The corrected target spectrum peaked near 5.02 MHz, with a fractional half-amplitude bandwidth of approximately 36%.

**Supplementary Results S2. Three-dimensional feedback and grid sensitivity** For direct transmission in the representative bifocal example, the highest pressure among seven off-plane probes was 134.8 mPa, compared with 175.2 mPa in the three-dimensional off-target evaluation region. Adaptive feedback started from a separate bifocal baseline (Supplementary Fig. S1c). The selected second update reduced maximum off-target pressure from 113.2 to 103.0 mPa, retained 92.3% of the weaker focal peak and increased $I$ from 0.658 to 0.763. Across the 12 selected surfaces in Fig. 4c, $Q$ ranged from 1.016 to 1.068. Two of the 12 skulls were used for parameter selection. In the remaining ten, median $Q$ was 1.051 for initial surfaces, 1.032 for selected single-update surfaces and 1.003 for adaptive-feedback surfaces; median $I$ for the latter two was 0.741 and 0.733, respectively. Reducing grid spacing from 0.0625 to 0.050 mm preserved the reduction in $Q$ relative to each initial field in all seven cases selecting updates; all ten selected surfaces had $Q > 1$ on the finer grid (Supplementary Fig. S2; Supplementary Tables S3 and S5).

**Supplementary Results S3. Residual initialisation and bifocal contour refinement** For the ten skulls outside the reference library, median $I$ after three updates was 0.307 for TT alone, 0.648 for nearest-neighbour residual, 0.651 for mean residual and 0.647 for Gaussian-kernel regression (Supplementary Figs. S3 and S4; Supplementary Table S4). On the same ten skulls, both contour-update protocols used seven full-wave solves (Fig. 4e). Median $I$ was 0.731 for standard updates and 0.841 for contour refinement, with six and eight skulls meeting the joint criteria, respectively. Median $Q$ changed from 1.021 to 1.026; the median fraction of summed squared peak absolute pressures within the two disks relative to the entire target plane changed from 35.65% to 33.17%. The protocols differed in their inner iteration budgets (Methods).

**Supplementary Results S4. Transcranial field reconstruction and local feature control** In Fig. 5b, the target pressure for the spherical cap was 23.5% of the intracranial maximum. The connected half-maximum region of the corrected principal peak had a volumetric IoU of 0.943 with the fitted equal-volume ellipsoid. In Fig. 5c, the water centre pressure was 7.2% of the mean along the arc. For 7 and A in Fig. 5d,e, the off-mask 95th percentiles of peak absolute pressure were 40.9 and 35.6 mPa, respectively. In the cat pattern (Fig. 5g), mean peak absolute pressure in the right eye increased from 19.02 to 21.58 mPa and the whole-mask mean from 14.43 to 16.91 mPa. IoU increased from 0.727 to 0.783, and the highest volumetric off-target pressure changed from 28.80 to 28.46 mPa (Supplementary Table S12).

**Supplementary Results S5. Common-aperture focal geometries** The common-aperture single- and dual-focus surfaces in Fig. 6 each comprised 3,793 emitters. The single-focus offset was 0.24 mm and the two focal IoUs were 0.789 and 0.813. These are independent common-aperture designs, distinct from the 9,361-site single-focus design in Fig. 5b and the 797-site bifocal design in Fig. 1.

### Supplementary Methods: Bifocal optimisation and paired comparisons

**Two bifocal comparisons.** In Supplementary Fig. S1, direct transmission uses the water reference. For the single-update surface, start from archived bifocal heights and calibrate the multifrequency model using the full-wave field for that geometry with a 4.5–5.5 MHz half-amplitude band. Normalise by the higher centre peak. The loss $L$ includes target-plane distribution error, a shortfall in mean centre pressure, excess off-target pressure and displacement penalties. Multiply the computed displacement by 0.5, 0.75 or 1 and evaluate predicted IoU $J$ between the half-maximum region (half the higher predicted centre value) and the union of the two disks. The full step gave the lowest $L - 0.04J$, with maximum per-site increment 0.072 mm. Both forward solves for control and correction used a 4–6 MHz half-amplitude band (Supplementary Table S1).

For each of the 12 paired skull designs in Fig. 4c, identify off-target peaks in its own initial field, taking up to 42 in descending peak order and adding samples in the neighbourhoods of the first 19. Weight high-pressure off-target points, use a displacement bound of 0.040 mm and apply 0.85 of the computed displacement. Compute one full-wave field for each of the initial and updated surfaces, selecting the surface with smaller $Q - 0.45I + 0.55\max(0, 0.69 - I)$.

**Propagation model and sampling.** The probes in Fig. 4b construct the signed waveform library. To compare finite sampling and full-volume peak search, read $P$ at seven off-plane probes in the same direct-transmission field and take the maximum over all voxels in the three-dimensional off-target region. Multiround updates sample independently from the current full-wave field. Sample the target plane every four grid steps, every two steps within 0.76 mm of either disk centre, and include the current peaks in both disks. Within the intracranial region excluding target spheres, find local peaks in $7 \times 7 \times 7$ neighbourhoods, select up to 26 in descending pressure order and add off-target voxels in $3 \times 3 \times 3$ neighbourhoods of up to the first 12 peaks. Merge duplicates.

For each sample, estimate propagation responses at 0.25 MHz intervals from 3.5 to 6.5 MHz. The path model gives phases and amplitudes for each emitter, and axial displacement updates the complex pressure at each frequency by the corresponding phase increment. Sum at each frequency and calculate root-mean-square amplitude $A$, weighted by the squared excitation spectrum. Normalise by the higher focal peak; let $v_0$ be the current full-wave value. For a candidate displacement, predict $v_0 + g[A(\Delta\mathbf{h}) - A(\mathbf{0})]$, where $g$ is the median $v_0/A(\mathbf{0})$ over samples in the two disks. This approximation predicts relative changes only; final metrics are taken from the full-wave field over the entire time window.

**Height updates.** Let $t_1, t_2$ be predicted values at the two current peak locations and $v_i$ at planar samples. Each sample is associated with the nearer target centre $j$ at distance $r_i$. The planar term compares $v_i$ with a radial distribution of central amplitude $t_j$ and half-maximum radius 0.40 mm. For distances exceeding 0.58 mm, penalise only excess above the desired value. Also penalise responses below $t_j/2$ inside disks or above it outside, with margin up to 0.018 near the circumference. Total weights for disk interior, rim band and exterior are 0.44, 0.32, 0.24, added at overlapping points. Let $L_{\mathrm{p}}$ denote the weighted sum of mean squared radial and threshold errors, with threshold-term coefficient 3.

Let $w_0$ be the normalised current weaker peak, $o_k$ the predicted off-target values and $[a]_+ = \max(a, 0)$. Approximate the smaller peak by $w = -\log[(e^{-45t_1} + e^{-45t_2})/2]/45$. Off-target weights $\omega_k$ are proportional to $([o_{k,0} - 0.68w_0]_+ + 0.02)^4$ and sum to one. With $M = \log\{\sum_k \omega_k \exp[60(o_k - w)]\}/60$, the off-target term and total loss for multiround feedback are

$$L_{\mathrm{o}} = \sum_k \omega_k \left(4[o_k - 0.96w]_+^2 + 0.28[o_k - 0.855w_0]_+^2\right) + 5[M + 0.060]_+^2,$$

$$L_{\mathrm{d}} = L_{\mathrm{p}} + 1.5(t_1 - t_2)^2 + 10\sum_{j=1}^{2}[b - t_j]_+^2 + \lambda L_{\mathrm{o}} + 0.038\,\langle u_i^2\rangle.$$

Here $u_i$ is the emitter displacement divided by the current displacement bound. The normalised pressure floor $b$ uses a 2.5 percentage-point margin above the retention requirement: $b = (R_{\min} + 0.025)P_{\mathrm{w},0}/P_{\mathrm{strong}}$, where $P_{\mathrm{strong}}$ is the current stronger focal pressure. Normally $\lambda = 1$, or 0 for plane-only and 3 for triple weighting. The equal-weight control sets all $\omega_k$ equal.

L-BFGS-B uses at most 36 iterations per round, with axial displacement limits of 0.032, 0.024 and 0.016 mm. Each site is bounded within $\pm 0.35$ mm relative to the water reference, with fixed lateral coordinates. Sites are fixed if the axial interpolation neighbourhood touches absorbing material. Continuous and rasterised positions are checked and displacements reduced as needed. These constraints apply to the numerical geometry.

### Supplementary Methods: Initialisation, timing and grid sensitivity

**Reference surfaces and height residuals.** Subtract the aperture-mean travel time from the 797 path times to obtain $\boldsymbol{\tau}$. For the water bifocal geometry, assign emitters on either side according to the sign of lateral coordinate $z$ to the target centres at $y = \pm 1$ mm. Integrate slowness along each straight path, convert relative delay to distance using water sound speed and divide by the direction cosine with the axial direction. Fit a cubic polynomial in lateral coordinates to this correction, subtract its mean and add it to two smoothly joined spherical sections to obtain the TT surface. Verify the calculated TT heights against archived heights site by site. The reference library uses the selected surfaces for the ten lowest scan numbers in Supplementary Table S2a; hashes of test medium files were checked against the library.

The root-mean-square difference between corresponding path times, $d_{ij} = \|\boldsymbol{\tau}_i - \boldsymbol{\tau}_j\|_2/\sqrt{797}$, measures model separation. The nearest neighbour minimises $d_{ij}$. Let $K_{ij} = \exp[-d_{ij}^2/(2\sigma^2)]$, where $\sigma$ is the median of 45 distances among ten reference skulls. For the test-model kernel vector $\mathbf{k}$, use

$$\mathbf{v} = (K + 0.4\,\mathrm{Id})^{-1}\mathbf{k}, \qquad \mathbf{a} = \mathbf{v} + \frac{1 - \mathbf{1}^{\mathsf{T}}\mathbf{v}}{10}\mathbf{1}, \qquad \mathbf{h}^0 = \Pi\left(\mathbf{h}^{\mathrm{TT}} + \sum_{j=1}^{10} a_j \mathbf{d}_j\right).$$

Here Id is the identity matrix. Coefficients sum to one and may be negative. Mean residual uses coefficients of 0.1; nearest neighbour assigns one to that neighbour and zero elsewhere. $\Pi$ clips heights within 0.35 mm of the water reference; if a point enters absorbing material, reduce its displacement relative to TT successively by a factor of 0.85. Propagation and three-dimensional fields are recomputed for all test skulls.

**Common optimiser for initialisation comparisons.** All four groups share multifrequency increment prediction, planar and balance terms, displacement penalty and off-target resampling. To make the pressure target independent of initialisation, use 90% of the median initial weaker peak of 206.98 mPa in the reference library as a common reference. The pressure-shortfall weight is 7, without a margin. The off-target term is $\sum_k \omega_k(4[o_k - 0.96w]_+^2 + 0.65[o_k - 0.855w_0]_+^2)$. The displacement bound is 0.032 mm per round, with at most 36 bounded quasi-Newton iterations. The initial field is round 0. To compare complete three-dimensional fields at each round, use $\mathcal{E} = (1 - I) + (1 - B) + [Q - 1]_+$ to record contour mismatch, focal imbalance and off-target peaks exceeding the weaker focus, where $B$ is focal balance. Recompute each round's loss from the full-wave field; model-predicted losses and sampled-point overlap are logged separately.

**Spatial sampling for contour refinement.** The final three refinement rounds in Fig. 4d,e use a 0.0625 mm grid, sampling the intracranial target plane every five nodes, adding every second node for distance $r \leq 0.82$ mm from the nearer centre and every node for $r \leq 0.575$ mm. For each side, distribute weights of 0.34, 0.36, 0.18 and 0.12 uniformly among the disk interior, $|r - 0.40| < 0.112$, exterior and $0.40 < r < 0.67$ regions, respectively (distances in mm), adding weights where regions overlap.

**Computational time.** Record solver execution time and simulation-call-to-save time for each run; the latter includes the former. Cumulative cost sums TT fitting, residual calculation and geometry checks, propagation-model construction and height search at each round, simulation calls and field evaluation. Shared medium preparation, queuing, startup and archiving are excluded from per-case time. Reference-library residual extraction and kernel construction are counted separately; generation of the existing designs is not charged again. Each group was run once, so timing differences include file caching and workstation load.

**Grid sensitivity.** After selection, the initial and selected surfaces for the ten evaluation skulls were recomputed at 0.050 mm spacing with unchanged continuous emitter coordinates. If the initial surface was selected, only one solve was needed. Use the same physical evaluation region, target spheres, bandwidth and peak definitions. Rediscretise the source and medium and determine a new time step. Compare only paired results within each grid; the finer-grid recalculations do not influence selection.

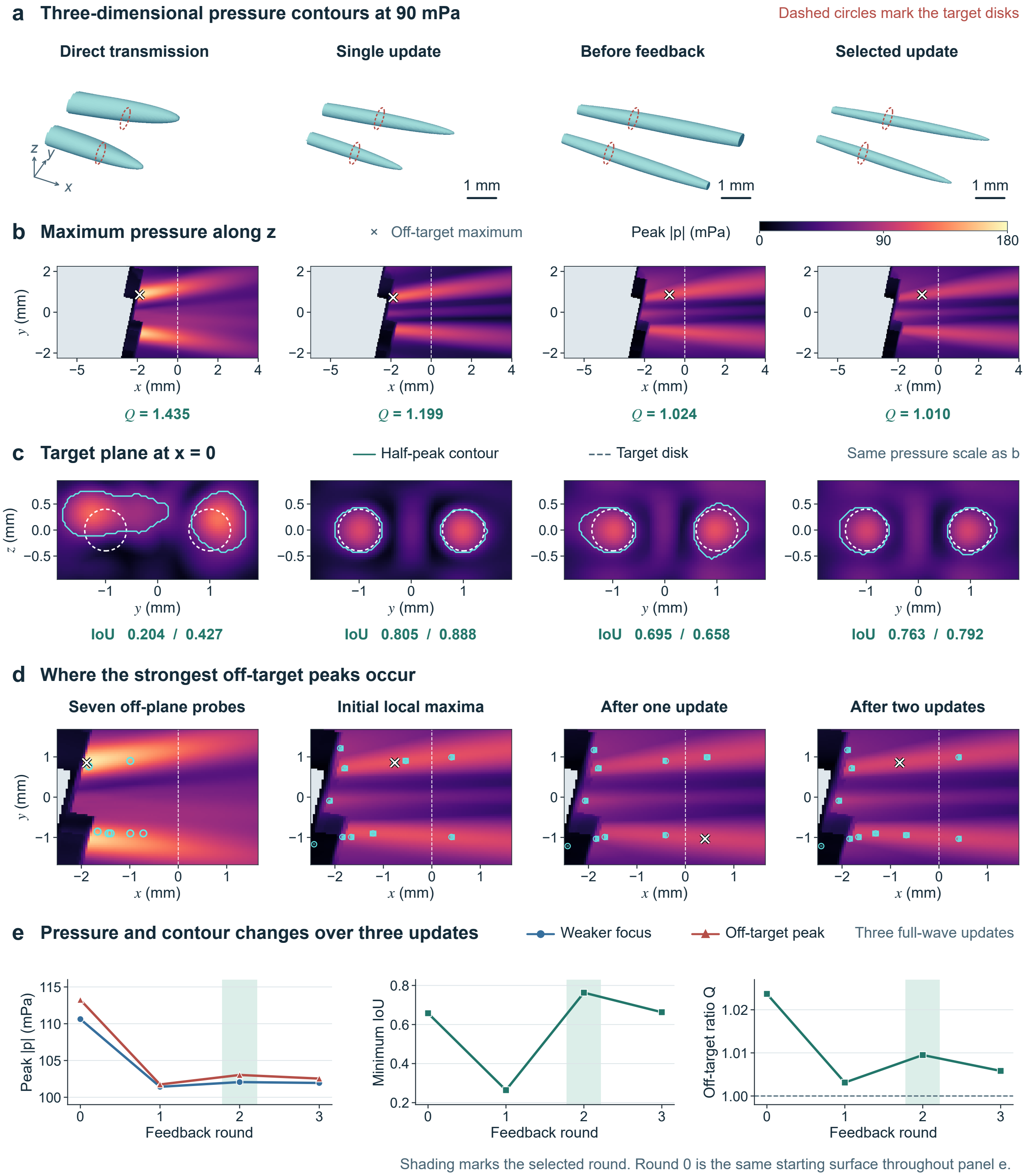


**Supplementary Figure S1 Fields along two height-correction paths in one skull.** Columns show direct transmission, single update, feedback baseline and the selected second update from that baseline. All use a 4–6 MHz half-amplitude band and 0.045 mm grid. **a** Three-dimensional isosurfaces of peak absolute pressure at 90 mPa. Dashed circles indicate targets. Isosurfaces are clipped to the recorded domain. **b** Maximum-intensity projection along $z$. Crosses mark the largest off-target peak and dashed lines the target plane. **c** Local target-plane fields, with solid half-maximum contours and dashed disk boundaries. **d** Circles in the left panel mark seven off-plane probes. The remaining panels show off-target local peaks and neighbouring samples in the feedback baseline and first two updates. Some samples overlap in projection. **e** Shading denotes the selected round. Round one has the lowest $Q$, but the right focal IoU falls to 0.264.

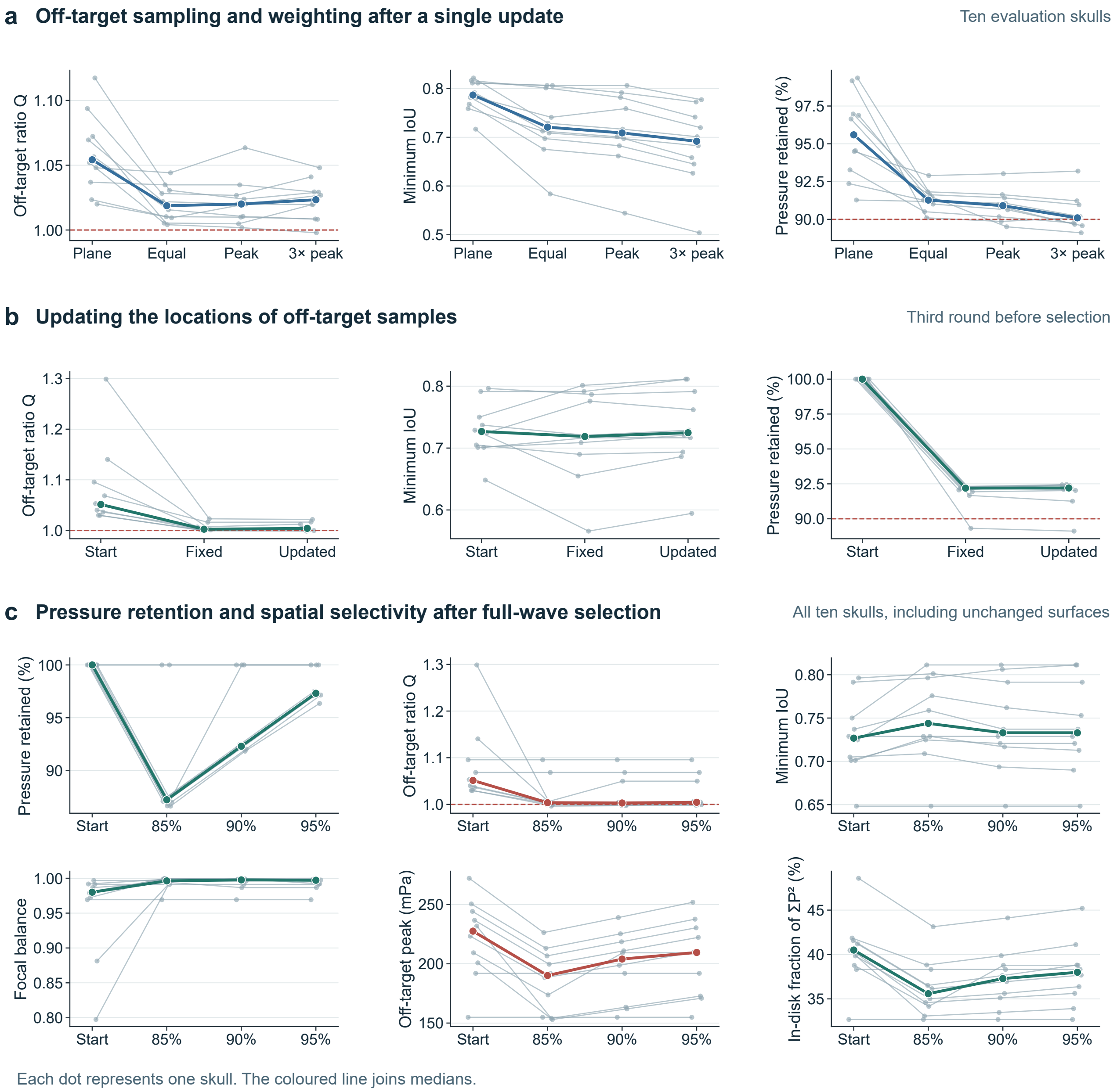



**Supplementary Figure S2 Effects of off-target sampling and pressure retention on bifocal fields.** Thin lines connect paired results for each skull and thick lines connect medians across ten skulls. Red dashed lines denote $Q = 1$ or 90% retention. **a** Full-wave results after one update with target-plane sampling alone, equal off-target weights, peak-dependent weights or a threefold increase in the latter penalty. **b** Fixed versus adaptive off-target sampling, showing the actual third-round fields without candidate selection. **c** Retention limits of 85%, 90% and 95%. Surfaces were selected by the same rule after three rounds, including cases retaining the baseline. Bottom right shows the fraction of summed squared peak absolute pressures within the two target disks. At 90% retention, the selected fields for fixed and adaptive sampling had median $Q$ of 1.002 and 1.003.

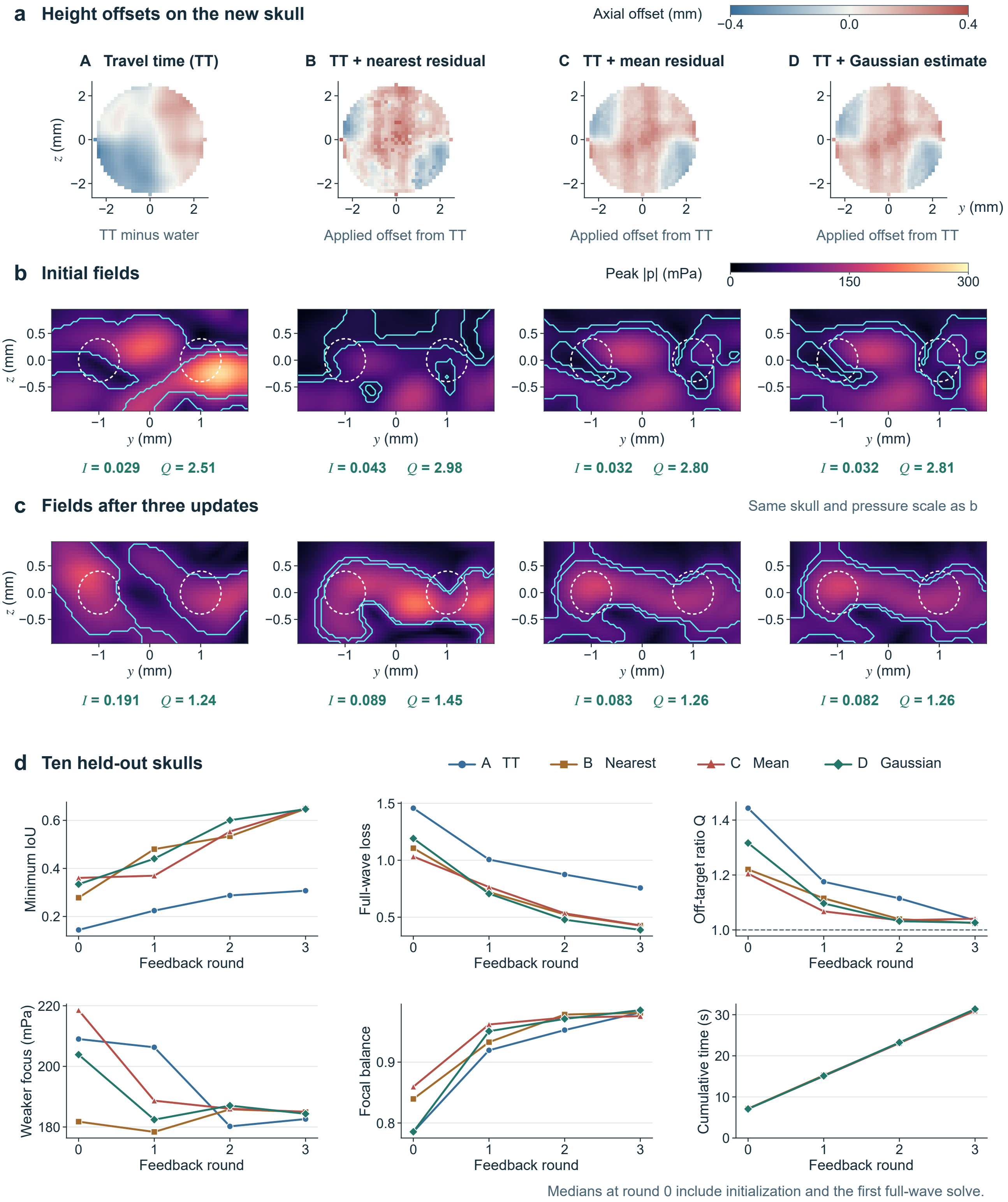


**Supplementary Figure S3 Bifocal reconstruction in new skulls from different initial heights. a** TT heights relative to the water surface for the first test case and height residuals added by the three methods. All four share the same lateral lattice. **b,c** Local target-plane pressures for the initial field and third update in this case. White dashed lines denote disks and cyan solid lines the half-maximum contours containing the in-disk peaks. $I$ is the smaller IoU and $Q$ uses the full three-dimensional evaluation region. **d** Median metrics for ten test skulls under the same update budget. Round zero is the first solve of the initial geometry. Loss $\mathcal{E}$ is calculated from full-wave overlap, balance and leakage ratio. Time includes initialisation, all height searches, simulations and field evaluation.

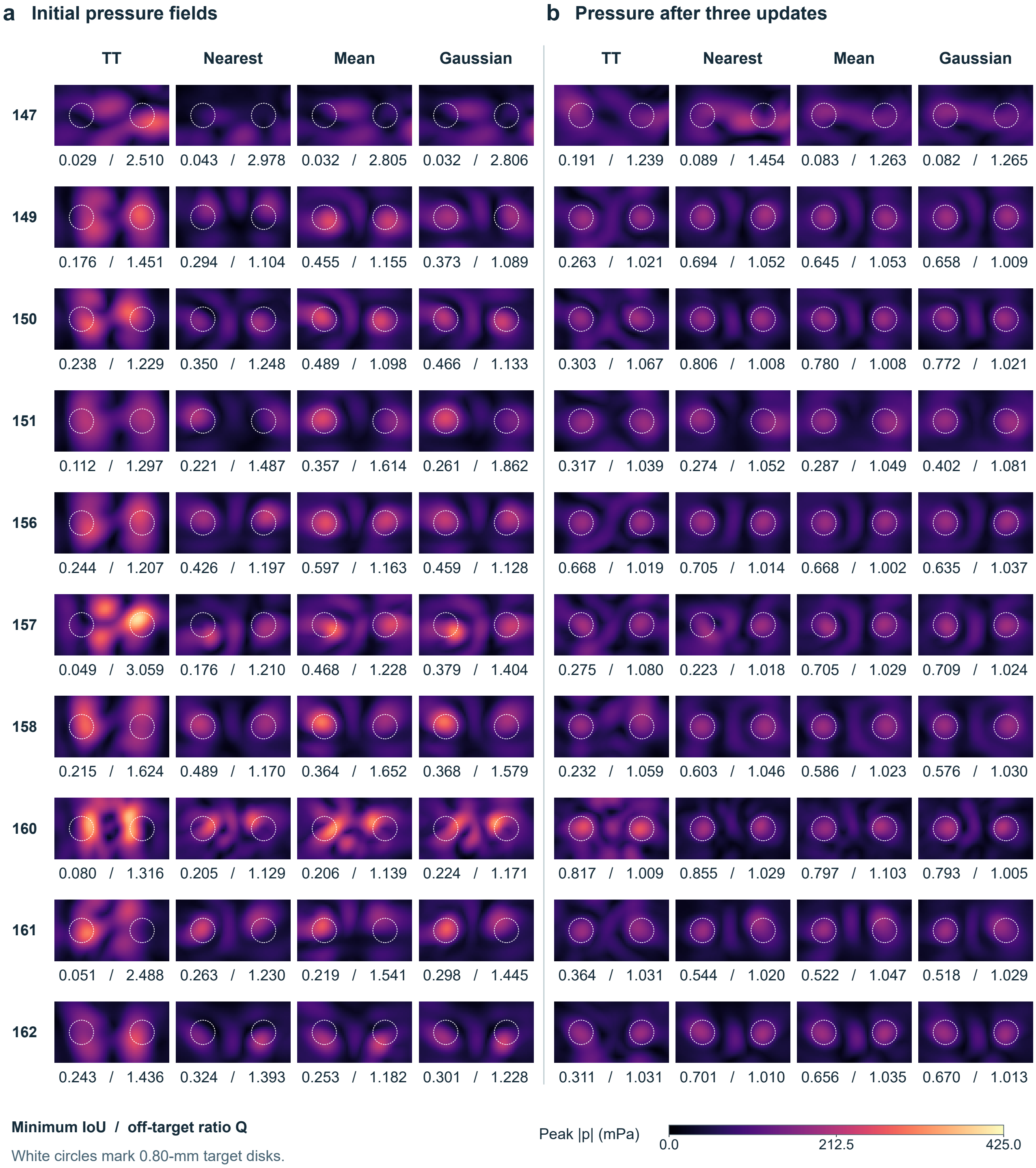


**Supplementary Figure S4 Paired fields for four initial surfaces in all test skulls.** Each row corresponds to one skull, identified by the dataset scan number. Groups show TT alone, nearest-neighbour, mean and Gaussian-kernel residual initialisation. **a** First full-wave solve. **b** Full-wave solve after three updates. Each map shows the target-plane region $|y| \leq 1.88$ mm, $|z| \leq 1$ mm on a common pressure scale. Values below the maps are $I$ and $Q$ calculated over their complete evaluation regions.

**Supplementary Table S1 Forward solves for the 40% bandwidth fields.** Numbers in parentheses identify the corresponding panels.

**a Water and transcranial focal fields**

| | | | | | Forward-solve wall time (s) | | Peak memory (MB) | |
|---|---|---|---|---|---|---|---|---|
| Case | Grid (points) | Step (mm) | Forward solves | Feedback updates | Selected | All | Host | GPU |
| Water single focus (2b) | $600 \times 360 \times 360$ | 0.045 | 1 | 0 | 91.00 | 91.00 | 5,499 | 7,975 |
| Water dual foci (2c) | $600 \times 360 \times 360$ | 0.045 | 1 | 0 | 90.90 | 90.90 | 5,478 | 7,975 |
| CT082 Single focus (5b) | $360 \times 375 \times 375$ | 0.060 | 2 | — | 390.06 | 1,140.85 | 5,358 | 7,415 |
| CT082 Dual foci (S1c) | $375 \times 180 \times 180$ | 0.045 | 2 | 1 | 414.46 | 757.21 | 1,649 | 3,307 |
| Bifocal, 12 skulls (4c) | $270 \times 125 \times 125$ | 0.0625 | 24 | 12 | 633.93 | 1,042.58 | 879 | 36,424 |

Bifocal comparisons cover direct transmission versus a single update and the initial versus single-update surfaces in 12 skulls. Iterative feedback is reported in Supplementary Table S3. The dash denotes a comparison of fixed geometries. Selected gives the solve time for the water or height-corrected field shown. For Fig. 4c, Selected sums one selected field per skull, whereas All includes both runs per skull (Supplementary Table S2a).

**b CT082 designs with 12.50 mm aperture and 3,793 emitters**

| | | | | | Forward-solve wall time (s) | | Peak memory (MB) | |
|---|---|---|---|---|---|---|---|---|
| Target | Grid (points) | Step (mm) | Time steps | Forward solves | Final | All | Host | GPU |
| Single focus (6a) | $360 \times 256 \times 256$ | 0.060 | 2,594 | 1 | 38.31 | 38.31 | 2,713 | 4,367 |
| Dual foci (6b) | $320 \times 256 \times 256$ | 0.060 | 2,594 | 1 | 33.23 | 33.23 | 2,469 | 4,087 |
| C-shaped arc (5c) | $320 \times 256 \times 256$ | 0.060 | 2,925 | 3 | 37.21 | 100.28 | 2,530 | 4,109 |
| Digit 7 (5d, 6c) | $320 \times 256 \times 256$ | 0.060 | 2,925 | 1 | 37.27 | 37.27 | 2,520 | 4,109 |
| Letter A (5e, 6d) | $320 \times 256 \times 256$ | 0.060 | 2,925 | 1 | 37.50 | 37.50 | 2,495 | 4,109 |
| USTC (5f, 6f) | $320 \times 256 \times 256$ | 0.060 | 2,925 | 3 | 37.27 | 100.23 | 2,514 | 4,109 |
| Cat (5g, 6e) | $320 \times 256 \times 256$ | 0.060 | 2,925 | 2 | 37.19 | 74.40 | 2,536 | 4,109 |

Final counts one forward solve per fixed geometry. The four patterns in Fig. 5d–g share the corresponding validation results with Fig. 6c–f; each run is counted once. The six designs in Fig. 6 share aperture and grid spacing, but grid size and time steps vary with the target.

**c Individual forward solves in a and b**

| Field | Grid (points) | Step (mm) | Time steps | Forward solves | Forward solve wall time (s) | Peak host memory (MB) | Peak GPU memory (MB) |
|---|---|---|---|---|---|---|---|
| 5b Single focus, cap | $360 \times 375 \times 375$ | 0.060 | 2,594 | 1 | 750.79 | 5,358 | 7,415 |
| 5b Single focus, corrected | $360 \times 375 \times 375$ | 0.060 | 2,594 | 1 | 390.06 | 5,346 | 7,415 |
| S1c Bifocal, direct | $375 \times 180 \times 180$ | 0.045 | 3,458 | 1 | 342.75 | 1,649 | 3,307 |
| S1c Bifocal, corrected | $375 \times 180 \times 180$ | 0.045 | 3,458 | 1 | 414.46 | 1,609 | 3,307 |
| 5c Arc, water | $320 \times 256 \times 256$ | 0.060 | 2,925 | 1 | 25.87 | 1,878 | 3,465 |
| 5c Arc, direct | $320 \times 256 \times 256$ | 0.060 | 2,925 | 1 | 37.20 | 2,530 | 4,109 |
| 5c Arc, corrected | $320 \times 256 \times 256$ | 0.060 | 2,925 | 1 | 37.21 | 2,498 | 4,109 |
| 5f USTC, water | $320 \times 256 \times 256$ | 0.060 | 2,925 | 1 | 25.78 | 1,889 | 3,465 |
| 5f USTC, direct | $320 \times 256 \times 256$ | 0.060 | 2,925 | 1 | 37.18 | 2,507 | 4,109 |
| 5f USTC, corrected | $320 \times 256 \times 256$ | 0.060 | 2,925 | 1 | 37.27 | 2,514 | 4,109 |
| 5g Cat, baseline | $320 \times 256 \times 256$ | 0.060 | 2,925 | 1 | 37.21 | 2,536 | 4,109 |
| 5g Cat, joint refinement | $320 \times 256 \times 256$ | 0.060 | 2,925 | 1 | 37.19 | 2,524 | 4,109 |

Forward-solve wall time (s) sums the `Total execution time` entries in the k-Wave logs. All includes the selected and illustrated control fields, or both stages per model in Fig. 4c. Counts and memory peaks cover the same runs as All. Peak host and GPU memory are the maxima of `Peak host memory in use` and `Peak device memory in use`, in the logged MB units. Panel c details individual contributions to the totals. Enlargements and sections reuse the original three-dimensional fields.

**Supplementary Table S2 Paired skull-model calculations, design-stage simulations and water-pattern timings.** Panel a details Supplementary Table S1a. Panels b and c cover separate calculations.

**a Bifocal evaluation across 12 skull models (Fig. 4c)**

| | | | | | Forward-solve wall time (s) | | | Peak memory (MB) | |
|---|---|---|---|---|---|---|---|---|---|
| Skull | Grid (points) | Step (mm) | Forward solves | Feedback updates | Initial | Refined | Both | Host | GPU |
| CT092 | $270 \times 125 \times 125$ | 0.0625 | 2 | 1 | 27.24 | 40.88 | 68.12 | 847 | 2,233 |
| CT093 | $270 \times 125 \times 125$ | 0.0625 | 2 | 1 | 27.25 | 41.20 | 68.45 | 879 | 2,233 |
| CT094 | $270 \times 125 \times 125$ | 0.0625 | 2 | 1 | 27.27 | 40.59 | 67.86 | 873 | 2,233 |
| CT084 | $270 \times 125 \times 125$ | 0.0625 | 2 | 1 | 26.20 | 38.04 | 64.24 | 849 | 29,649 |
| CT089 | $270 \times 125 \times 125$ | 0.0625 | 2 | 1 | 26.81 | 46.27 | 73.08 | 867 | 31,667 |
| CT132 | $270 \times 125 \times 125$ | 0.0625 | 2 | 1 | 27.10 | 47.52 | 74.62 | 877 | 31,667 |
| CT134 | $270 \times 125 \times 125$ | 0.0625 | 2 | 1 | 26.47 | 46.14 | 72.61 | 877 | 31,667 |
| CT136 | $270 \times 125 \times 125$ | 0.0625 | 2 | 1 | 26.54 | 46.58 | 73.12 | 858 | 31,667 |
| CT137 | $270 \times 125 \times 125$ | 0.0625 | 2 | 1 | 25.98 | 42.26 | 68.24 | 845 | 2,233 |
| CT140 | $270 \times 125 \times 125$ | 0.0625 | 2 | 1 | 27.92 | 114.86 | 142.78 | 873 | 36,424 |
| CT141 | $270 \times 125 \times 125$ | 0.0625 | 2 | 1 | 27.31 | 105.40 | 132.71 | 842 | 36,424 |
| CT143 | $270 \times 125 \times 125$ | 0.0625 | 2 | 1 | 25.62 | 111.13 | 136.75 | 867 | 36,424 |

CT140 retained its initial field and the other 11 models their refined fields. Peaks are the higher values in each pair. The GPU log gives no per-process breakdown.

**b Additional k-Wave runs during library construction and geometry search**

| Calculation | Grid (points) | Step (mm) | Forward solves | Reciprocal solves | Solver wall time (s) | Peak host memory (MB) | Peak GPU memory (MB) |
|---|---|---|---|---|---|---|---|
| CT082 response library (4b) | $375 \times 180 \times 180$ | 0.045 | 0 | 22 | 1,257.68 | 1,611 | 3,257 |
| Bifocal, initial design (6b) | $320 \times 256 \times 256$ | 0.060 | 1 | 0 | 33.26 | 2,497 | 4,087 |
| Arc, design water (5c) | $320 \times 256 \times 256$ | 0.060 | 1 | 0 | 25.86 | 1,884 | 3,465 |
| Arc, design direct (5c) | $320 \times 256 \times 256$ | 0.060 | 1 | 0 | 37.17 | 2,530 | 4,109 |
| 7, initial (5d) | $320 \times 256 \times 256$ | 0.060 | 1 | 0 | 37.18 | 2,490 | 4,109 |
| A, initial (5e) | $320 \times 256 \times 256$ | 0.060 | 1 | 0 | 37.19 | 2,504 | 4,109 |
| USTC, initial (5f) | $320 \times 256 \times 256$ | 0.060 | 1 | 0 | 37.77 | 2,489 | 4,109 |
| Cat, two pre-baseline designs (5g) | $320 \times 256 \times 256$ | 0.060 | 2 | 0 | 74.42 | 2,515 | 4,109 |
| Cat, pressure waveforms (5g) | $320 \times 256 \times 256$ | 0.060 | 7 | 0 | 258.71 | 2,491 | 4,059 |
| Cat, reciprocal responses (5g) | $320 \times 256 \times 256$ | 0.060 | 0 | 45 | 1034.44 | 2,534 | 4,101 |
| Cat, other candidates (5g) | $320 \times 256 \times 256$ | 0.060 | 21 | 0 | 781.26 | 2,537 | 4,109 |

Times and peaks use the log fields in Supplementary Table S1. The CT082 library was reused for replay and counted once. Waveform and reciprocal-response calculations for the cat refinement were separate. Initial bifocal height search and model evaluation (Fig. 6b) took 167.56 s in a separate script, whose hardware configuration was not recorded. Other transcranial geometry searches and feedback updates in this table were not timed separately.

**c Water Green-function calculations (Fig. 2d, e)**

| Pattern | Plane grid (points) | Step (mm) | Height search (s) | Evaluation and output (s) | Script wall time (s) | Peak host memory (MB) | GPU use |
|---|---|---|---|---|---|---|---|
| Digit 7 | $224 \times 224$ | 0.180 | 16.03 | 4.98 | 21.01 | 1,364 | — |
| Letter A | $224 \times 224$ | 0.180 | 15.69 | 4.98 | 20.67 | 1,365 | — |

Each pattern was recomputed in a separate CPU process with eight FFT workers. Timing began on entering the optimisation routine and ended on its return. Height-search time ends after final quantisation. Evaluation includes integration over 51 frequencies, waveform calculation, checks and output, but excludes independent time-domain integral recalculation. The shared computational kernel was constructed once in the original run (1.27 s), not charged to either pattern. Peak host memory is the Windows peak working set of each process at completion of output, including kernel initialisation, in decimal MB. No GPU was used.

**Supplementary Table S3  Focal pressures, contours and spatial distribution before and after feedback.**

**a  One skull at common bandwidth and 0.045 mm grid**

| Surface | $\mathrm{IoU}_-$ | $\mathrm{IoU}_+$ | $P_-$ | $P_+$ | $P_{\mathrm{out}}$ | $B$ | $Q$ | $F_2$ (%) | $F_3$ (%) |
| --- | --- | --- | --- | --- | --- | --- | --- | --- | --- |
| Direct transmission | 0.204 | 0.427 | 122.1 | 127.8 | 175.2 | 0.956 | 1.4351 | 26.1 | 2.56 |
| Single update | 0.805 | 0.888 | 106.3 | 113.3 | 127.4 | 0.938 | 1.1988 | 42.3 | 4.39 |
| Feedback baseline | 0.695 | 0.658 | 110.6 | 112.6 | 113.2 | 0.983 | 1.0237 | 25.0 | 2.57 |
| Baseline, round 1 | 0.633 | 0.264 | 102.0 | 101.4 | 101.7 | 0.994 | 1.0031 | 21.7 | 2.22 |
| Baseline, round 2 | 0.763 | 0.792 | 102.2 | 102.1 | 103.0 | 0.999 | 1.0095 | 22.6 | 2.34 |
| Baseline, round 3 | 0.663 | 0.745 | 101.9 | 102.2 | 102.5 | 0.998 | 1.0058 | 22.9 | 2.35 |
| Corrected, round 1 | 0.625 | 0.723 | 102.4 | 104.6 | 105.3 | 0.979 | 1.0286 | 32.7 | 3.31 |
| Corrected, round 2 | 0.667 | 0.711 | 102.7 | 102.9 | 103.5 | 0.998 | 1.0077 | 31.4 | 3.18 |
| Corrected, round 3 | 0.658 | 0.717 | 103.1 | 103.4 | 103.7 | 0.997 | 1.0051 | 31.2 | 3.16 |

Subscripts $-$ and $+$ denote disks at $y = -1$ and $+1$ mm, respectively. All pressures are peak absolute pressures in mPa. $P_{\mathrm{out}}$ is the highest off-target peak and $B$ is the ratio of the weaker to the stronger focal peak. $F_2$ and $F_3$ are fractions of summed squared peak pressures within the target-plane disks and three-dimensional target spheres, respectively. At 90% retention of the weaker focal peak relative to the baseline, round two was selected. In an exploratory comparison starting from the single-update surface, 95% retention was required; all three rounds altered the contours excessively, so the corrected surface was retained.

**b  Medians for ten evaluation skulls on a 0.0625 mm grid**

| Surface | $\mathrm{IoU}_-$ | $\mathrm{IoU}_+$ | $P_-$ | $P_+$ | $P_{\mathrm{out}}$ | $B$ | $Q$ | $F_2$ (%) | $F_3$ (%) |
| --- | --- | --- | --- | --- | --- | --- | --- | --- | --- |
| Initial | 0.783 | 0.727 | 219.2 | 210.7 | 227.5 | 0.980 | 1.0514 | 40.5 | 4.04 |
| Fig. 4c selected | 0.752 | 0.759 | 199.3 | 200.9 | 204.4 | 0.987 | 1.0320 | 39.0 | 3.94 |
| Adaptive, 85% | 0.773 | 0.767 | 183.5 | 184.3 | 190.1 | 0.996 | 1.0037 | 35.6 | 3.66 |
| Adaptive, 90% | 0.787 | 0.750 | 198.7 | 199.9 | 204.0 | 0.998 | 1.0030 | 37.3 | 3.86 |
| Adaptive, 95% | 0.787 | 0.745 | 203.9 | 205.4 | 209.5 | 0.997 | 1.0045 | 38.0 | 3.90 |
| Fixed, 90% | 0.787 | 0.752 | 198.7 | 200.0 | 203.7 | 0.997 | 1.0020 | 37.5 | 3.85 |

The second row uses the ten skulls in Fig. 4c that were not used for parameter selection. Median minimum IoU was 0.741 for the selected single-update surfaces and 0.733 for adaptive sampling with 90% retention. Adaptive and fixed refer to whether volumetric off-target sampling positions change between rounds. Each column is a separate median, so a ratio of medians may differ from the median of per-skull ratios.

**c  Paired results at 90% retention**

| Scan | Selected round | $R$ (%) | $I_0$ | $I$ | $P_{\mathrm{w},0}$ | $P_{\mathrm{w}}$ | $Q_0$ | $Q$ | Extra time (s) |
| --- | --- | --- | --- | --- | --- | --- | --- | --- | --- |
| 094 | 0 | 100.0 | 0.729 | 0.729 | 141.3 | 141.3 | 1.0956 | 1.0956 | 24.18 |
| 084 | 3 | 92.1 | 0.705 | 0.694 | 258.4 | 238.0 | 1.0530 | 1.0040 | 24.56 |
| 089 | 3 | 92.2 | 0.701 | 0.721 | 214.6 | 197.8 | 1.0401 | 1.0043 | 24.64 |
| 132 | 3 | 92.4 | 0.750 | 0.811 | 243.1 | 224.8 | 1.0300 | 1.0021 | 23.97 |
| 134 | 2 | 92.4 | 0.791 | 0.806 | 237.1 | 219.0 | 1.0299 | 0.9980 | 23.58 |
| 136 | 0 | 100.0 | 0.737 | 0.737 | 199.3 | 199.3 | 1.0498 | 1.0498 | 23.00 |
| 137 | 3 | 92.2 | 0.701 | 0.717 | 228.4 | 210.6 | 1.0363 | 1.0014 | 22.75 |
| 140 | 0 | 100.0 | 0.648 | 0.648 | 179.6 | 179.6 | 1.0684 | 1.0684 | 24.29 |
| 141 | 2 | 91.8 | 0.725 | 0.762 | 178.4 | 163.9 | 1.2988 | 0.9974 | 24.22 |
| 143 | 3 | 92.0 | 0.796 | 0.791 | 176.0 | 162.0 | 1.1404 | 0.9998 | 24.34 |

Scan numbers identify skulls in the dataset. Subscript 0 denotes the initial surface; selecting round 0 retains this surface. Additional time includes all three new forward solves per skull, including unselected rounds. Initial fields were previously computed for the same medium and bandwidth.

**Supplementary Table S4 Initialisation, convergence and computational cost for ten test skulls.**

**a Medians of full-wave metrics at each round**

| Start | Round | $\mathrm{IoU}_-$ | $\mathrm{IoU}_+$ | $I$ | $P_-$ | $P_+$ | $P_{\mathrm{w}}$ | $P_{\mathrm{out}}$ | $B$ | $Q$ | $\mathcal{E}$ |
|---|---|---|---|---|---|---|---|---|---|---|---|
| TT | 0 | 0.210 | 0.227 | 0.144 | 242.5 | 269.0 | 209.0 | 342.3 | 0.785 | 1.443 | 1.457 |
| Nearest | 0 | 0.371 | 0.313 | 0.278 | 200.1 | 195.4 | 181.8 | 220.8 | 0.840 | 1.220 | 1.106 |
| Mean | 0 | 0.471 | 0.361 | 0.361 | 257.2 | 234.6 | 218.5 | 272.9 | 0.859 | 1.205 | 1.032 |
| Gaussian | 0 | 0.429 | 0.334 | 0.334 | 240.1 | 212.4 | 203.9 | 263.4 | 0.786 | 1.316 | 1.191 |
| TT | 1 | 0.237 | 0.272 | 0.224 | 208.5 | 209.6 | 206.3 | 241.4 | 0.919 | 1.175 | 1.006 |
| Nearest | 1 | 0.551 | 0.505 | 0.480 | 184.1 | 185.5 | 178.4 | 198.5 | 0.933 | 1.115 | 0.721 |
| Mean | 1 | 0.428 | 0.487 | 0.370 | 192.5 | 195.8 | 188.7 | 212.1 | 0.962 | 1.068 | 0.764 |
| Gaussian | 1 | 0.440 | 0.506 | 0.440 | 186.5 | 188.8 | 182.4 | 206.7 | 0.951 | 1.097 | 0.706 |
| TT | 2 | 0.304 | 0.360 | 0.287 | 185.2 | 184.4 | 180.2 | 200.7 | 0.953 | 1.115 | 0.875 |
| Nearest | 2 | 0.692 | 0.638 | 0.534 | 187.7 | 187.8 | 185.8 | 195.6 | 0.978 | 1.039 | 0.524 |
| Mean | 2 | 0.642 | 0.609 | 0.553 | 189.6 | 189.4 | 186.0 | 194.5 | 0.973 | 1.035 | 0.534 |
| Gaussian | 2 | 0.655 | 0.637 | 0.601 | 188.2 | 187.9 | 187.1 | 193.8 | 0.971 | 1.032 | 0.478 |
| TT | 3 | 0.426 | 0.555 | 0.307 | 183.8 | 185.0 | 182.6 | 189.8 | 0.982 | 1.035 | 0.757 |
| Nearest | 3 | 0.703 | 0.713 | 0.648 | 185.0 | 187.7 | 184.9 | 189.8 | 0.981 | 1.024 | 0.426 |
| Mean | 3 | 0.745 | 0.675 | 0.651 | 185.9 | 185.1 | 185.0 | 190.7 | 0.976 | 1.041 | 0.428 |
| Gaussian | 3 | 0.702 | 0.715 | 0.647 | 185.9 | 186.2 | 184.4 | 189.0 | 0.985 | 1.026 | 0.388 |

All pressures are in mPa. Round 0 evaluates the initial geometry and round 3 is the final field under the fixed budget. Components are medians taken separately. Lower $\mathcal{E}$ indicates a smaller combined deviation in contour overlap, focal balance and off-target peaks exceeding the weaker focus.

**b Median cost per skull**

| Start | TT (ms) | Extra (ms) | Initial (ms) | Inner steps | Solves | Solve (s) | Cumulative (s) |
|---|---|---|---|---|---|---|---|
| TT | 15.44 | 0.32 | 15.76 | 108.0 | 4 | 22.02 | 31.24 |
| Nearest | 15.35 | 0.35 | 15.69 | 108.0 | 4 | 22.08 | 30.95 |
| Mean | 15.08 | 0.32 | 15.40 | 108.0 | 4 | 22.07 | 30.99 |
| Gaussian | 14.87 | 0.35 | 15.23 | 108.0 | 4 | 22.04 | 31.37 |

Additional cost includes residual calculation and geometry checks; TT also uses a zero residual and the same feasibility checks. Solve time is from the CUDA logs. Cumulative time includes initialisation, geometry search, simulation calls and metric calculation. One-time preparation of the reference library took 0.371 s.

**c Cost to first meet common field criteria**

| Criteria | Start | Met | Not met | Updates | Solves | Cumulative time (s) |
|---|---|---|---|---|---|---|
| Main | TT | 1 | 9 | 2.0 | 3.0 | 22.90 |
| Main | Nearest | 4 | 6 | 2.5 | 3.5 | 27.46 |
| Main | Mean | 2 | 8 | 2.5 | 3.5 | 26.90 |
| Main | Gaussian | 3 | 7 | 3.0 | 4.0 | 31.25 |
| Relaxed | TT | 2 | 8 | 2.5 | 3.5 | 26.63 |
| Relaxed | Nearest | 7 | 3 | 1.0 | 2.0 | 15.80 |
| Relaxed | Mean | 8 | 2 | 2.0 | 3.0 | 22.36 |
| Relaxed | Gaussian | 8 | 2 | 2.0 | 3.0 | 22.86 |

Main criteria are $I \geq 0.70$, $B \geq 0.90$ and $Q \leq 1.10$; relaxed criteria are $I \geq 0.50$, $B \geq 0.80$ and $Q \leq 1.30$. The final three columns give medians among successful cases only. A dash denotes no successful case under the budget. Unsuccessful cases were followed through the fourth solve, and successful models may differ between groups.

**Supplementary Table S5 Grid sensitivity and cost of additional full-wave calculations.**

**a Recalculation of fixed surfaces on two grids**

| Scan | $Q_{0,c}$ | $Q_c$ | $Q_{0,f}$ | $Q_f$ | $I_c$ | $I_f$ | $R_c$ | $R_f$ |
| --- | --- | --- | --- | --- | --- | --- | --- | --- |
| 094 | 1.0956 | 1.0956 | 1.1020 | 1.1020 | 0.729 | 0.716 | 1.000 | 1.000 |
| 084 | 1.0530 | 1.0040 | 1.0614 | 1.0114 | 0.694 | 0.659 | 0.921 | 0.916 |
| 089 | 1.0401 | 1.0043 | 1.0326 | 1.0023 | 0.721 | 0.699 | 0.922 | 0.915 |
| 132 | 1.0300 | 1.0021 | 1.0479 | 1.0126 | 0.811 | 0.776 | 0.924 | 0.921 |
| 134 | 1.0299 | 0.9980 | 1.0336 | 1.0051 | 0.806 | 0.772 | 0.924 | 0.922 |
| 136 | 1.0498 | 1.0498 | 1.0435 | 1.0435 | 0.737 | 0.722 | 1.000 | 1.000 |
| 137 | 1.0363 | 1.0014 | 1.0295 | 1.0030 | 0.717 | 0.696 | 0.922 | 0.918 |
| 140 | 1.0684 | 1.0684 | 1.0696 | 1.0696 | 0.648 | 0.638 | 1.000 | 1.000 |
| 141 | 1.2988 | 0.9974 | 1.2987 | 1.0045 | 0.762 | 0.761 | 0.918 | 0.915 |
| 143 | 1.1404 | 0.9998 | 1.1086 | 1.0293 | 0.791 | 0.779 | 0.920 | 0.898 |

Subscripts $c$ and $f$ denote 0.0625 and 0.050 mm grids; 0 denotes the initial surface on the corresponding grid. Peaks and retention are computed independently for each grid. Source rasterisation, medium interpolation and time step change with grid spacing.

**b Each independent call counted once**

| Comparison | Forward solves | Solver execution (s) | Simulation call (s) |
| --- | --- | --- | --- |
| Repeat simulation | 1 | 5.83 | 8.93 |
| Development step and weight comparisons | 18 | 99.31 | 126.63 |
| Development multiround updates | 18 | 99.91 | 126.60 |
| Representative bifocal replay and updates | 7 | 442.77 | 464.54 |
| Feedback and ablations in ten skulls | 140 | 767.51 | 981.93 |
| Four initialisations in ten test skulls | 160 | 879.19 | 1118.90 |
| Finer-grid recalculation of fixed designs | 17 | 253.08 | 287.69 |
| Total | 361 | 2547.60 | 3115.22 |

Previously computed fields in Supplementary Tables S1 and S2 are excluded. Simulation calls include solver execution, input preparation and output writing; the two columns are not additive. Geometry search, medium-library preparation and post-simulation field evaluation are excluded. The two six-update paths in Fig. 4d,e share the first three updates; the 60 additional fields and two development trials are not included in this table.

**Supplementary Table S6    Sources and forward simulations for transcranial fields.** Each comparison uses the same per-emitter amplitude.

| Panel | Geometry | $N$ | Pitch (mm) | $a_i$ | $\Delta t$ (ns) | Duration ($\mu$s) |
|---|---|---:|---:|---:|---:|---:|
| 5b | Single focus | 9,361 | 0.180 | 0.365076 | 6.0432 | 15.67 |
| S1c | Dual foci | 797 | 0.15625 | 1 | 4.5328 | 15.67 |
| 4c | 12 additional skulls | 797 | 0.15625 | 1 | 5.845–6.489 | 15.67 |
| 5c | C-shaped arc | 3,793 | 0.180 | 1 | 6.0431 | 17.67 |
| 5d | 7 | 3,793 | 0.180 | 0.544025 | 6.0431 | 17.67 |
| 5e | A | 3,793 | 0.180 | 0.583689 | 6.0431 | 17.67 |
| 5f | USTC | 3,793 | 0.180 | 1 | 6.0431 | 17.67 |
| 5g | Cat | 3,793 | 0.180 | 0.728973 | 6.0431 | 17.67 |

For each row, $a_i$ is the coefficient applied to a unit-peak additive pressure pulse, rounded to six decimal places. Both the spherical cap and height-corrected single-focus surfaces used the arithmetic mean amplitude of the original single-focus design. Supplementary Table S1 lists grids and solve counts. Initial and final surfaces for 7, A, USTC and the cat, water and transcranial bifocal surfaces, target templates and calibration coefficients accompany the source data.

**Common arrival time for the single focus.** Let $r_i$ be lateral radius and $R = (r_{\max}^2 + 8.85^2)^{1/2}$. The spherical-cap height $-(R^2 - r_i^2)^{1/2}$ was rounded to the nearest 0.045 mm node, with six candidate layers on either side. Recorded responses to reverse excitation of amplitude 0.31 at the target were divided by 0.31. Let $q_{ik}(t)$ be the response, $m_i = \max_t |q_{i0}(t)|$, and $m_{20}$ and $m_{50}$ the 20th and 50th percentiles of $m_i$. The time search covered 0.63 $\mu$s on either side of the median absolute-peak time at central layers. For each time and polarity $\sigma = \pm 1$, maximise at each emitter

$$U_{ik} = \frac{\sigma[0.18q_{ik}(t - \Delta t) + 0.64q_{ik}(t) + 0.18q_{ik}(t + \Delta t)]}{\max(m_i, m_{20})} - 0.034(k/6)^2, \qquad -6 \leq k \leq 6.$$

Select the common time and polarity maximising $\sum_i \omega_i \max_k U_{ik}$. The weights are

$$\omega_i \propto [0.80 + 0.52(r_i/r_{\max})^2]\,\mathrm{clip}(m_i/m_{50}, 0.32, 1.28)^{0.46}.$$

The selected time was 9.610 $\mu$s.

**Spectral search for the single focus.** A 0.20 $\mu$s cosine taper was applied at either end of each waveform; 21 frequencies were evaluated at 0.125 MHz intervals. Let $H_{ikf}$ be the contribution after spectral conversion, $k = 0$ denote the initially selected height, $B_f = \sum_i H_{i0f}$ and $b_f = |B_f|/\max_f |B_f|$. Weights in equation (5) were $w_f \propto (b_f + 0.45)/\max(b_f, 0.24)^2$, summing to one, and $c_i^2 = \sum_f w_f |H_{i0f}|^2$. At each round, use current spectrum $A_f$ to calculate $z_f = w_f A_f^*$ and select the height among recorded $k = 0, \pm 1, \pm 2$ maximising

$$\mathrm{Re} \sum_f H_{ikf} z_f - 0.012\, c_i |k|\, \|\mathbf{z}\|_2.$$

Rank increases relative to current heights, testing all positions, the top third and the top 512 in that order. Accept the first candidate improving $F$ by more than $10^{-7}$. Stop when no improvement is found or after 11 rounds. Eleven rounds were performed, moving 541 emitters relative to the first selection, with maximum displacement 0.090 mm.

**Numerical source and waveform.** The additive source is $s(t) = K \sin[2\pi f_c(t - 10\sigma)] \exp[-(t - 10\sigma)^2/(2\sigma^2)]$, where $K$ normalises the discrete absolute peak to one. The window extends from 0 to $20\sigma$, rounding the final sample upwards. Numerical amplitudes were not absolutely calibrated to a particular optical fluence, material conversion efficiency or hydrophone measurement. Control and corrected surfaces share amplitude within each group. Spectral reconstruction in Fig. 3e,f uses regularised spectral conversion; the discrete-frequency search in equation (5) uses the direct ratio of new to old excitation spectra.

**Supplementary Table S7  Multifrequency optimisation for two foci.** Each column describes one bounded search.

| Parameter | CT082 transcranial | 12 initial adaptation | 12 full-wave feedback |
| --- | ---: | ---: | ---: |
| Plane samples including foci | 2,403 | 627 | 1,371 |
| Additional 3D samples | 229 | 210–246 | 297–416 |
| $(b, a)$ | $(0.025, 0.955)$ | $(0.04, 0.94)$ | $(0.04, 0.95)$ |
| Disk, rim, outside, foci | $0.40, 0.30, 0.16, 0.14$ | $0.47, 0, 0.30, 0.19$ | $0.41, 0.29, 0.11, 0$ |
| $(\lambda, \delta\ [\mathrm{mm}])$ | $(0.010, 0.060)$ | $(0.021, 0.050)$ | $(0.022, 0.040)$ |
| Displacement bounds (mm) | $\pm 0.072$ | $\pm 0.050$ | $\pm 0.040$ |
| Iteration, line-search limits | 68, 19 | 37, 12 | 52, 15 |
| Relative function tolerance | $10^{-9}$ | $10^{-7}$ | $10^{-8}$ |
| Iterations | 14 | 11–19 | 10–22 |

**Targets and weights.** Distances, times and frequencies are in mm, $\mu$s and MHz. Let $[x]_+ = \max(x, 0)$. Regional weights are shared uniformly among their samples and added where regions overlap. The design centres are $(0, \pm 0.990, 0)$ and $d$ is the planar distance to the nearer centre. The target is $T = b + a \exp[-\log(a/(0.5 - b))(d/0.40)^2]$. The three columns use planar square grids of pitch 0.09, 0.18 and 0.125, respectively; the first two cover $\pm 2.16$ and the third samples every other recorded-plane grid point. The first two add both centres, and the third adds the two simulated peak nodes. The boundary band is $|d - 0.40| < 0.12$ or $0.14$ (third column). Let $e = v/s - T$. In columns one and three, replace $e$ by $[e]_+$ for $d > 0.58$, including samples between foci.

$$L = \sum_{j \in \text{plane}} w_j e_j^2 + \sum_{j \in G} g_j [v_j - c]_+^2 + B + \lambda \, \text{mean}_i [(u_i/\delta)^2].$$

In equation (6), $D$ comprises in-disk points and $\eta$ is $10^{-7}, 10^{-6}, 10^{-6}$, respectively. The first column uses $s = \max(0.5, 1 + \mathcal{L}_{20}(v_C) - \mathcal{L}_{20}(p_C^0))$, where $\mathcal{L}_\beta(q) = \log \sum_j \exp(\beta q_j)/\beta$ and $C$ denotes the two centres. $B = 0.75[0.98\bar{p}_C^0 - \bar{v}_C]_+^2$. In columns two and three, $s = 1$ and $B$ is 0 and $0.6 \sum_{j \in C'} [0.995 - v_j]_+^2$, respectively, with $C'$ denoting the initial peak locations. The three values of $c$ are $0.91, 0.91, 0.92$. Volumetric sample weights are proportional to $[p_j^0 - 0.54]_+^2 + 0.012$, $[p_j^0 - 0.70]_+^2 + 0.020$, $([p_j^0 - 0.67]_+ + 0.02)^4$, Their sums are 0.32, 0.50 and 1.35, respectively.

**Three-dimensional sampling and surface selection.** The first two columns sample archived fields of the same skull with a 4.5–5.5 MHz half-amplitude band every seven grid points. Fluid points at $-4 \leq x \leq 6$, $|x| \geq 0.27$ are grouped by the sign of $z$, retaining up to six strong points per group and layer. For $|x| < 0.585$ the three-dimensional Gaussian template must be below 0.30. If more than 250 points remain, retain the strongest 180 and 70 evenly spaced in the remaining pressure-ranked list; then remove points within 0.42 of either design centre. The third column identifies up to 42 local peaks outside the target spheres with a $7^3$ neighbourhood, adds the $3^3$ neighbourhoods of the first 19 peaks, merges duplicates and retains in-domain fluid points more than 0.397 from the design centres.

The CT082 water control starts from the existing water surface, uses the planar loss in column one, normalises by the model centre peak, omits volumetric terms and uses a $\pm 0.060$ height bound with seven iterations. In water and through bone, the step factor minimising $L - 0.04J$ is chosen from 0.5, 0.75 and 1. $J$ compares the planar points above half the larger predicted centre value with the union of the two disks. The 12 skulls use a full initial step and 85% of the feedback displacement, both bounded within 0.35 of the water surface. Sites whose axial interpolation neighbourhood touches bone are held fixed.

**Geometry checks and selection.** CT082 checks three layers on either side of the nearest baseline-height node. The 12 skulls check six layers with offsets $-2$ to $+3$ from the node below baseline height. Initial adaptation normalises by the higher of the two archived centre values. Let $I$ be the smaller IoU of the two connected half-maximum regions with their nominal disks. The surface minimising $Q - 0.45I + 0.55[0.69 - I]_+$ is selected. Per-case counts and selections are in the source data. The single-site trial displacement in Fig. 4c is 0.180 mm, and its final displacement relative to the water surface is 0.213 mm.

**Supplementary Table S8 Arc constraints and initialisation for Fig. 5c.** Distances are in mm.

| Region | Sampling condition | Weight | Residual |
| --- | --- | --- | --- |
| Arc core | $d < -0.125$ | 0.28 | $v - T$ |
| Arc band | $d \leq 0$ | 0.44 | $v - T$ |
| Boundary | $\lvert d\rvert < 0.085$ | 0.30 | $v - T$ |
| Background | $d > 0.135$ | 0.40 | $[v - T]_+$ |
| Arc interior | $y < 0.58,\ \sqrt{y^2 + z^2} < 0.71$ | 0.40 | $v - T$ |

**Path model.** At the midpoints of 56 equal segments along each straight path, CT sound speed $c$ and absorption $\alpha$ were trilinearly interpolated. Let $r$ be path length, $X$ the axial span and $c_w = 1.5$ mm/$\mu$s. Overbars denote path averages; define

$$E_r = r(\overline{1/c} - 1/c_w), \qquad B_r = (r - X)(1/\bar{c} - \overline{1/c}), \qquad D_r = -0.1\,5^{1.5} r\bar{\alpha}.$$

The multifrequency model for bifocal, USTC and cat designs uses $\tau = r/c_w + 0.97(E_r + 1.10B_r)$, $g = 10^{0.8D_r/20}$ and $b_i = \mathrm{median}_j[(x_j - x_i)/(c_w r_{ji})]$. Delays at each sample are centred by subtracting their median across paths. Thirteen frequencies span 3.5–6.5 MHz at 0.25 MHz intervals, with $W_f \propto \exp[-2\log 2\,(f - 5)^2]$ normalised to sum to one.

Equation (8) starts from the excess delays and gains above. Reciprocal recordings at nine fixed positions provide per-emitter delay offsets, slopes estimated with $\pm 0.090$ displacements and relative log gains. Let $q_k$ be the squared distance from the sample to calibration point $k$, after scaling the three coordinate differences by $0.75, 0.70, 0.70$, respectively. Normalise weights $\exp[-(q_k - q_{\min})/4]/\max(q_k, 10^{-9})^{1.25}$ and multiply by $\exp(-0.04q_{\min})$. Add the interpolated slope times the difference between initial and calibration heights to the delay offset. Multiply the gain by the exponential of the interpolated log gain. In water, $d_{ji} = l_{ji} = 0,\ g_{ji} = 1$. The pulse was zero-padded by 12 samples at either end, differentiated by cubic splines and normalised to its absolute peak. Fractional delays were distributed linearly between adjacent time samples.

**Semicircular arc.** Let $d$ denote the shortest distance to $(0, \cos\theta, \sin\theta)$ for $-\pi/2 \leq \theta \leq \pi/2$, minus 0.20. Merge 49 equally spaced angular samples, a $27 \times 27$ grid of pitch 0.12, and points of pitch 0.06 within $|d| < 0.14$, yielding 1,209 unique samples. The target is $T = 0.025 + 0.975\exp[-\log(0.975/0.475)((d + 0.20)/0.20)^2]$. Let $v = A/\bar{A}_{\mathrm{core}}$. Minimise the sum of weighted regional mean squared residuals listed in the table, with one-sided background residuals, plus

$$0.30\,\mathrm{mean}_{\mathrm{int}}[v - 0.12]_+^2 + 0.15[0.80 - \bar{A}_{\mathrm{core}}/A_*]_+^2 + 0.0018\,\mathrm{mean}[(u/0.12)^2].$$

Here $A_*$ is the largest core mean among the initialisations and $u$ is relative to the spherical cap. Bounds are 0.69 on either side of the cap and at least five 0.045 grid steps from bone. Every fourth arc point gives 13 phase reference points. Two pointwise assignments and three backpropagated phase-superposition initialisations are compared; the transcranial group additionally includes the water surface and its path-delay-corrected version. Optimise the two lowest-loss initialisations in each group and retain the lower final loss (96 iterations, tolerance $4 \times 10^{-7}$). The selected transcranial seed assigns zero-indexed emitter $i$ to reference $(83i + \lfloor i/11 \rfloor) \bmod 13$, wrapping the 5 MHz phase to obtain axial displacement. Water retains mirror symmetry in $z$, followed by full-wave refinement suppressing the response near the centre ($\pm 0.063$, 58 iterations, tolerance $3 \times 10^{-7}$). This surface is used for both water and direct-transmission controls.

**Water reference refinement.** Merge the arc, coarse grid and central $19 \times 19$ grid at 0.045 pitch, normalising by the mean for $d \leq -0.10$. The weights of all points, core, $d \geq 0.19$, and disks of radii 0.65 and 0.30 are 0.10, 0.42, 0.21, 0.24 and 0.62, respectively. Use the baseline field as target, capping the last three groups at 0.20, 0.115 and 0.025 and setting the innermost group directly to 0.025. Keep one-sided residuals only for $d \geq 0.19$ and use displacement penalty $0.012\,\mathrm{mean}[(u/0.05)^2]$.

**Supplementary Table S9 Multifrequency design preceding the pattern fits.** Bounds are relative to the input surface of each stage.

| Target | Initial geometry | Bound (mm) | Iteration limit | Step factor |
| --- | --- | ---: | ---: | ---: |
| 7 | Existing equal-amplitude stroke surface | 0.050 | 75 | 1 |
| A | Existing equal-amplitude surface, first search | 0.050 | 74 | 1 |
| A | Opening constraint, second search | 0.050 | 56 | 0.80 |
| USTC | Existing joint transcranial design | 0.070 | 75 | 1 |
| Cat | Existing equal-amplitude feature surface | 0.050 | 75 | 1 |

**Initial geometries and templates.** Each row starts from an archived surface and its 40% bandwidth forward field in the same CT. The USTC water control takes 0.90 times the multifrequency displacement before signed-pulse refinement (continued below). For 7 and A, $d$ is the distance to the stroke centreline. The polyline for 7 passes through $(-1.35, 1.8)$, $(1.35, 1.8)$, $(-0.486, -1.8)$. The two legs of A connect $(\pm 1.35, -1.8)$ to $(0, 1.8)$ and the crossbar connects $(\pm 0.81, -0.36)$. Both strokes satisfy $d \leq 0.40$. USTC letter centres are $(\pm 1.5, \pm 1.5)$, with centreline bounding boxes of $2.0 \times 2.1$; the template is $2^{-(d/0.18)^2}$, where $d$ is the distance to the nearest stroke. The cat is scaled to ink height 5.40, with ink defined by grayscale below 128 and holes smaller than 0.15 $mm^2$ filled. Distance $d$ to the ink defines $\exp[-(d/0.112)^2/2]$. The last two masks are thresholded at 0.5.

**Multifrequency adaptation.** For 7 and A, sample strokes and planar points at 0.135 pitch. Equation (7) uses $E_r + B_r$ and nine-point calibration without additional absorption attenuation. $W_f$ is the normalised squared amplitude spectrum of $s_d$, and $b_i$ uses the median over planar points in the delay slope. USTC and cat use every third template grid point; the eyes and nose of the cat add every second point. Normalise 7, USTC and cat by the 85th in-target percentile, using in-target points for $D$ in equation (6) and $\eta = 10^{-6}$. In-target, boundary and background weights are 0.36, 0.28 and 0.16. The target for 7 is $0.035 + 0.90 \exp[-\log(0.90/0.465)(d/0.4)^2]$ and its boundary is $|d - 0.4| < 0.16$. For USTC, map template $t$ to $0.06 + 0.88\, \mathrm{clip}((t - 0.10)/0.80, 0, 1)$ and match the baseline in-target mean. For the cat, use the baseline field as target, with lower limits for left eye, nose and right eye of 1, 0.90 and 0.98 times the right-eye mean and additional weights of 0.39, 0.34 and 0.18.

In addition to weighted squared error, a target mean below 0.98 of baseline incurs a relative squared shortfall penalty of weight 0.80. The bound for volumetric extra points is $\max(1.03, 0.83 \max_G p^0)$, with weights proportional to $[p^0 - 0.58]_+^2 + 0.015$ and summing to 0.31. The displacement penalty is $0.018\, \mathrm{mean}[(u/0.050)^2]$. Compare step factors 0.55, 0.75, 0.90 and 1, ranking loss minus 0.025 times predicted IoU plus 0.012 times predicted peak-pressure ratio. Predicted IoU uses half the 97th in-target percentile; the peak ratio is the extra-point maximum divided by the 10th in-target percentile.

**Opening in letter A.** Exclude strokes within $-0.36 < z < 1.80$, $|y| < 0.375(1.80 - z)$. Correct equation (6) using the first full-wave increment minus the model increment, scaled by the projection of the candidate displacement onto the first displacement. The second search samples the opening at 0.045 pitch and assigns weights 0.34, 0.38, 0.12, 0.35 and 0.17 to strokes, boundary, exterior background, opening and centreline, respectively. Penalise squared excess when the opening-to-stroke mean ratio exceeds 80% of baseline. Compare coefficients 0.65 and 1.90, taking 0.80 times the latter displacement after iteration 18.

**Candidate selection.** The first search for A gives the opening weight 0.32. Both searches normalise by the baseline centreline peak, with coefficients $(0.95, 0.25, 0.014)$ and $(1.25, 0.38, 0.016)$ for squared centreline mean shortfall below 0.985 of baseline, squared extra-point excess and normalised mean-squared displacement, respectively. Extra-point limits are 1.04 and 1.12. The first search uses 14 iterations. The second compares step factors 0.80, 0.90 and 1, selecting on predicted overlap, opening ratio, centreline coverage, low-percentile pressure and volumetric peak. Function tolerances are $10^{-8}$ and $5 \times 10^{-8}$; the other pattern predesigns use $10^{-8}$.

#### Supplementary Table S9 (continued)  Sampling and candidate selection

**Planar fit.** Distances are in mm and times in $\mu$s. Using $\mathcal{L}_\beta$ from Supplementary Table S7, define

$$s = \max\{s_{\min}, 1 + \mathcal{L}_\beta(v_D) - \mathcal{L}_\beta(p_D^0)\}.$$

The planar residual is $v/s - T$. For 7 and USTC, use the mask point set $D$ and $(\beta, s_{\min}) = (20, 0.60)$; for A, use 85 centreline points and $(24, 0.55)$; for the cat, $s = 1$. For 7, retain only positive residuals for $d > 0.55$. For USTC and the cat, boundary bands comprise points within 0.15 and 0.22 of the mask boundary, respectively, and only positive residuals are counted in background outside the band. Mean floors and volumetric peak bounds apply directly to $v$. Displacements are scaled by 0.050. L-BFGS-B retains eight vector pairs and allows 19 line-search steps. In the transcranial designs for 7, USTC and the cat, fix sites if the nearest node or any of four layers above or below it has absorption exceeding $10^{-8}$.

**Additional three-dimensional samples.** Sample the baseline field every seven grid points along each axis, retaining fluid points at $-4 \le x \le 6$, $|x| \ge 0.27$ and $|y|, |z| \le 3.60$. For $|x| < 0.585$, require planar template values below 0.30. Group each layer by the sign of $z$, retaining up to six strong points per group for 7 and A, or five for USTC and the cat. If the total exceeds 250, retain the strongest 180 and up to 70 evenly sampled from the remaining pressure-ranked points. For A, add off-stroke fluid points in $5^3$ neighbourhoods of pitch 0.045 around recorded off-target peaks; the second search merges positions from both baseline fields and removes duplicates.

**Two searches for A.** The target is $T = b + a[(0.50 - b)/a]^{(d/0.40)^2}$. In the opening, take the smaller of $T$ and $c + q \exp[-((d - 0.40)/w)^2]$. The two sets of $(b, a, c, q, w)$ are $(0.08, 0.80, 0.14, 0.22, 0.20)$ and $(0.07, 0.81, 0.12, 0.16, 0.085)$. Both count only positive residuals in exterior background at $d > 0.54$; the second also applies this rule in the opening and excludes it from the boundary band $|d - 0.40| < 0.14$. Volumetric samples are uniformly weighted initially, then weighted by $([\max(p^0, p^1) - 0.52]_+ + 0.035)^3$, where $p^1$ is the first full-wave update.

Let $P_*$ be the original centreline peak, $p$ the candidate centreline 10th percentile, $p_0$ its original value and $n$ the number of points reaching their own centreline half-maximum. The first search compares displacement limits 0.032 and 0.050 and step factors 0.65, 0.86 and 1, minimising $L + 0.22[(p_0 - p)/P_*]_+^2 + 0.03[85 - n]_+$. The two opening weights in the second search start from the preceding displacement and zero displacement, respectively. The denominator of the opening ratio $R$ is the stroke mean excluding centreline samples; its upper bound is $R_*$. Predicted IoU $J$ uses half the centreline peak and excludes centreline samples within $|y|, |z| \le 2.25$. Let $g$ be the extra-point peak; $p, g$ are in Pa. Select the candidate minimising

$$-0.85J + 0.80[R - R_*]_+ + 0.20R + 0.20[g/p - 1.66]_+ + 0.04[85 - n]_+ + 0.25[0.045 - p]_+/P_*.$$

**USTC water control.** The multifrequency predesign omits bone delays, attenuation and extra volumetric samples. Signed Gaussian-envelope 5 MHz sinusoidal pulses are then summed in water with $1/r$ spreading, $\sigma = \sqrt{2 \log 2}/(2\pi)$, and relative delays linearly distributed at 0.010 intervals. Normalise peaks by the initial centreline 72nd percentile. Sample every eleventh centreline point from the first and every third planar grid point within $|y|, |z| \le 3.44$. The centreline target is 0.95 and the planar target is template $t$. The centreline and planar $t \ge 0.5$, $t < 0.2$, $|t - 0.5| \le 0.28$ weights are 0.43, 0.38, 0.13, 0.36, multiplied by $1 + 0.15[T - 0.55]_+$. Background $t < 0.2$ counts only positive residuals. Add to weighted squared residuals 0.44 times the mean squared centreline shortfall below 0.83 and $0.014\,\mathrm{mean}[(u/0.100)^2]$. Displacements are bounded by the intersection of original geometric bounds and $\pm 0.15$; L-BFGS-B allows 62 iterations, 18 line-search steps and function tolerance $10^{-7}$. Choose the lowest-loss step factor among 0.72, 0.88 and 1. The resulting coordinates serve both water and direct-transmission controls.

**Supplementary Table S10  Pattern height updates with full-wave feedback.** The first three numerical columns give sample counts for fitting; the last column is the fixed evaluation threshold.

| Target | Plane | In target | Additional 3D points | Displacement bound (mm) | Threshold (mPa) |
| --- | ---: | ---: | ---: | ---: | ---: |
| 7 | 939 | 281 | 99 | 0.102 | 48.199 |
| A | 944 | 324 | 103 | 0.102 | 42.730 |
| USTC | 2,141 | 548 | 118 | 0.102 | 19.420 |
| Cat, Round 1 | 2,156 | 618 | 118 | 0.102 | 10.922 |
| Cat, Round 2 | 2,156 | 618 | 118 | 0.075 | 10.922 |

**Sampling.** The difference between Euclidean distance transforms outside and inside the target mask on the 0.045 mm grid gives the signed distance $d$ by bilinear interpolation, negative inside. Planar points have pitch 0.18, with 0.12 grid points added for $|d| < 0.12$; merge duplicates and retain intracranial samples. For 7 and A, sample 13 coarse and 20 fine steps on either side of each axis centre; for USTC and cat use 19 and 28. Let $D = \{d < -0.075\}$, $M = \{d \leq 0\}$, $E = \{|d| < 0.115\}$ and $B = \{d > 0.095\}$. Within $|x| \leq 3.9$, $\sqrt{y^2 + z^2} \leq 3.40$, retain intracranial points with $d > 0.13$ or $|x| > 0.69$. From the strongest 5,600 baseline points, select in descending pressure order up to 118 points separated by at least 0.23 to form $G$.

**Target and loss.** Normalise by the 90th percentile within $M$ among planar samples in the current full-wave field, with $\eta = 0$ in equation (6). Let $q_{96}$ be the normalised 96th percentile in $M$. The target is

$$T_j = \min\left(q_{96}, 0.055 + \frac{0.89}{1 + \exp(d_j/0.060)}\right), \quad e_j = v_j - T_j, \qquad e_j \leftarrow [e_j]_+ \ (j \in B).$$

Weights for $D, M, E, B$ are 0.26, 0.25, 0.32 and 0.76. For A, assign an additional 0.17 to the intersection of $B$ with ellipse $(y/0.36)^2 + [(z - 0.21)/0.45]^2 < 1$, comprising five samples. USTC interletter gaps use the boundary and background weights. Let $\bar{v}_M$ be the mask mean and $c_j$ the bound for additional samples. The loss is

$$\begin{aligned} L_{\text{mask}} = {} & \sum_j w_j e_j^2 + 1.5[0.965\bar{p}_M^0 - \bar{v}_M]_+^2 + 0.016 \,\text{mean}_i[(u_i/0.055)^2] \\ & + 0.043 \log\left(\frac{1}{|G|} \sum_{j \in G} \exp(10[v_j - c_j]_+^2)\right) + L_{\text{feature}}. \end{aligned}$$

Here $c_j = 0.50$ for $d > 0.13$ and 0.92 for other additional samples. The first three patterns have $L_{\text{feature}} = 0$. For the cat, four-connected components identify outline, eyes and nose. Additional weights are 0.25 for the outline and 0.125 for each other feature. In round one, each feature mean must reach 0.975 times its initial value; $L_{\text{feature}}$ is 0.32 times the sum of squared shortfalls. Round two imposes an additional lower bound of 0.985 times the pre-round-one means of the eyes and nose, taking the larger of the two bounds, raises the corresponding template floors and increases their penalty coefficient to 1.6.

**Geometry bounds and stopping.** Each round starts at zero displacement, checking six layers on either side of the nearest 0.060 mm node. The bound towards bone is the smaller of the tabulated limit and the distance to the first positive-direction bone node minus 0.180 mm, with negative bounds set to zero. Each round reached the 69-iteration limit, with relative function tolerance $5 \times 10^{-7}$, 16 line-search steps and eight quasi-Newton vector pairs. The last solution of each round was used in a new three-dimensional forward calculation. No separate slope threshold was imposed between adjacent emitters.

**Supplementary Table S11 Constraints and displacement combinations for local refinement of the cat.** The first four values are target increases in feature means and the last two are target reductions in weighted off-target responses, in mPa.

| Candidate | Left eye | Nose | Outline | Right eye | Plane | Volume |
| --- | ---: | ---: | ---: | ---: | ---: | ---: |
| 1 | 3.75 | 0.28 | 0.30 | 0.04 | 0.79 | 0.78 |
| 2 | 4.80 | 0.37 | 0.38 | 0.04 | 1.00 | 1.15 |
| 3 | −0.06 | 0.14 | 0.12 | 0.05 | Five constraints below | |
| 4 | −0.44 | 0.17 | 0.18 | 0.08 | Five constraints below | |

**Feature responses.** The baseline after the second whole-pattern update provided 7,134 signed waveforms. The target plane includes all target points, off-mask points at or above the 86th percentile, and every other background grid point. Volumetric background excludes the mask extruded to $|x| \leq 0.55$, selecting 145 points separated by at least 2.8 grid steps from the strongest 9,500 points at $|x| > 0.05$. Four feature weights are shared uniformly within their regions. Negative planar background weights combine sample mean, tail mean above the full-background 95th percentile and exponentially weighted peak, with coefficients 0.25, 0.43, 0.32. Exponential planar and volumetric weights are proportional to $\exp[(P - P_{\max})/\tau]$, with $\tau = 0.75$ and 1.6 mPa, respectively.

In mPa, each waveform is weighted by $\exp[(|p(t)| - P)/0.065]$, dropping terms below $2 \times 10^{-4}$, normalising and multiplying by $\operatorname{sgn} p(t)$ and the spatial weight. For six reciprocal propagations, responses are recorded at six layers around each emitter and calibrated by the ratio of baseline weighted pressure to the reciprocal reconstruction. Four-point cubic-interpolated responses are differentiated using central differences of $\pm 0.0005$ mm.

**Displacement solution.** Let $\mathbf{b}$ be the targets in the table, $\mathbf{f}$ the weighted pressure changes and $H$ their Jacobian. At current displacement $\mathbf{u}$, solve $\min_{\mathbf{d}} \|\mathbf{d}\|_2^2/2$ subject to $H\mathbf{d} \geq \mathbf{b} - \mathbf{f}(\mathbf{u}) + H\mathbf{u}$ and per-site displacement bounds. Solve the nonnegative dual with L-BFGS-B, update the linearisation point and stop when all predicted increases meet the bounds or shortfalls are at most 0.004 mPa. Candidates 1 and 2 have bounds $\pm 0.014$ mm relative to baseline and at most six linearisations. Candidates 3 and 4 start from candidate 1, with bounds $\pm 0.011$ mm and at most eight linearisations. Inner iteration limits are 230 and 220, and relative function tolerances $10^{-12}$ and $10^{-11}$, respectively.

The 12,491 waveforms of candidate 1 update five negative weight groups for planar background 95th percentile, mean, maximum and two volumetric peaks partitioned at $y = -0.55$ mm. The percentile uses Gaussian weights of width 0.36 mPa; exponential scales for planar and volumetric peaks are 0.48 and 0.42 mPa. The five reduction margins relative to baseline are $(0.32, 0.12, 0.38, 0.80, 0.55)$ for candidate 3 and $(0.55, 0.20, 0.66, 1.30, 0.90)$ mPa for candidate 4. Add changes of candidate 1 relative to baseline to these margins, requiring reductions of at least 0.09 mPa.

**Combination and validation.** Linear predictions from the four full-wave field increments relative to baseline maximise the left-eye mean increase. Combination coefficients are nonnegative and sum to at most one. Nose and outline increases must be at least 0.08 and 0.11 mPa; planar background peak, 95th percentile and mean must decrease by at least 0.11, 0.09 and 0.06 mPa. Volumetric peak reductions are set to 0.19 or 0.43 mPa. Both combinations are recomputed by full-wave simulation. The first starts the whole-target-plane refinement, with displacement coefficients $(0, 0.207358, 0, 0.525466)$ and maximum actual displacement 0.004334 mm.

**Supplementary Table S12 Full-wave evaluation of the cat pattern.** Feature columns give regional means of peak absolute pressure. $F$ is the target share of summed squared peaks, $P_{95}$ the off-mask target-plane 95th percentile and $P_{\text{out}}$ the maximum volumetric off-target pressure. Pressures are in mPa. The bold row is the refined surface in Fig. 5g.

| Surface | Left eye | Right eye | Nose | Outline | $F$ (%) | IoU | $P_{95}$ | $P_{\text{out}}$ |
|---|---|---|---|---|---|---|---|---|
| Whole-pattern design | 16.79 | 19.02 | 20.17 | 13.43 | 54.95 | 0.727 | 11.33 | 28.80 |
| Feature refinement | 19.57 | 19.13 | 20.50 | 13.77 | 57.51 | 0.749 | 11.14 | 28.61 |
| 1a | 25.27 | 23.00 | 21.69 | 15.65 | 64.36 | 0.715 | 12.18 | 37.62 |
| 1b | 24.51 | 22.63 | 21.36 | 15.29 | 62.82 | 0.719 | 12.07 | 35.51 |
| 2a | 23.52 | 22.34 | 21.82 | 15.90 | 64.41 | 0.729 | 12.26 | 32.15 |
| 2b | 24.80 | 22.94 | 22.06 | 16.03 | 65.69 | 0.729 | 12.20 | 34.26 |
| 3a | 23.42 | 22.42 | 22.14 | 15.87 | 66.52 | 0.748 | 11.43 | 30.90 |
| 3b | 22.59 | 21.65 | 22.97 | 15.64 | 66.38 | 0.748 | 11.17 | 30.19 |
| 4a | 23.41 | 22.02 | 21.65 | 15.77 | 66.45 | 0.781 | 11.17 | 31.41 |
| 4b | 23.20 | 21.86 | 21.40 | 15.67 | 66.18 | 0.779 | 11.10 | 31.50 |
| Blend 1 | 22.89 | 21.92 | 22.01 | 15.66 | 66.35 | 0.768 | 11.18 | 29.51 |
| Blend 2 | 21.54 | 20.82 | 21.86 | 15.06 | 64.91 | 0.779 | 10.92 | 28.65 |
| Peak constraint 1 | 22.88 | 21.75 | 20.90 | 15.68 | 66.42 | 0.780 | 11.06 | 30.24 |
| Peak constraint 2 | 22.72 | 21.65 | 20.59 | 15.65 | 66.34 | 0.782 | 11.01 | 30.55 |
| **Joint refinement** | 22.60 | 21.58 | 21.19 | 15.55 | 66.15 | 0.783 | 11.02 | 28.46 |

**Joint constraints on the full target plane and volumetric off-target peaks.** Start from the first combination after feature refinement (coefficients given below Supplementary Table S11). In each round, record signed waveforms at all $121 \times 121$ target-plane nodes. The three-dimensional region uses the baseline intracranial mask excluding the cat mask extruded to $|x| \leq 0.55$ mm. Outside the target plane, identify up to 480 local peaks in $5 \times 5 \times 5$ neighbourhoods, in descending order. Calculate $F$ using peak absolute pressure at all grid points and IoU at the fixed threshold of 10.9223 mPa.

Backpropagate each group of waveforms with the time-domain weights used for feature refinement. Round one takes means in four feature regions, weights planar background by local peaks and separately suppresses the high-pressure tail and strong volumetric peaks. Round two adds weight to low-pressure strokes and background near threshold. Divide volumetric peaks at $y < -0.4$ mm into two groups by the sign of $x$, with the remaining peaks forming a third group. Rounds three and four retain some of the preceding peak constraints. Round four weights volumetric peaks proportionally to $[P - 26.55]_+^2$ and low outline values proportionally to $\min(3.6, [13.7 - P]_+)$, with pressures in mPa.

The four rounds compute 7, 10, 8 and 5 reciprocal response groups. The same minimum-norm displacement solver uses a 0.016 mm per-site bound and up to eight linearisations per round. Each nonnegative dual optimisation uses at most 320 steps, relative function tolerance $10^{-13}$ and shortfall tolerance 0.004 mPa. Two sets of constraints per round yield two candidate surfaces, each evaluated by a full three-dimensional solve. The first three rounds proceed with candidates 1a, 2b and 3a. Round four raises the inner target by 0.010 mPa and averages new and old displacements after the first iteration.

**Validation of combined surfaces.** Use nonnegative coefficients summing to one to combine the feature-refined surface and eight candidates. Maximise the weighted sum of left-eye, right-eye, outline and planar background means with weights 1, 0.55, 3 and −4. Using linear estimates of local peak pressures, bounds for volume and planar off-target peaks are 29.5 and 22.0 mPa for blend 1 and 28.6 and 21.75 mPa for blend 2. The coefficient-weighted planar background 95th percentile must not exceed 11.42 mPa and the nose mean must be at least 20.65 mPa. Combine heights and recompute fields. Starting from blend 1, perform reciprocal calculations for strong planar peaks and three groups of volumetric peaks with exponential scale 0.65 mPa. Use the round-four displacement solution and some constraints from the first two rounds, validating the two peak-constrained surfaces by full-wave calculations. Finally include both blends and both peak-constrained surfaces in the linear programme. Set linear prediction bounds of 28.45, 21.24 and 11.14 mPa on volumetric peak, planar peak and weighted 95th percentile, respectively, and recompute the full field of the resulting combination. Coefficients and masks are given in the source data.
